# Mighty Mouse: a pose foundation model for head-fixed mice that adapts without forgetting

**DOI:** 10.64898/2026.12.09.772775

**Authors:** Lenny Aharon, Xinming Dai, Yinuo Cheng, Hanjun Li, Yizi Zhang, Tianshu Tan, Aurelien Aberlenc, Lior Aharon, Shailaja Akella, Corbett Bennett, Matias Cavelli, Fanny Cazettes, Kevin Cross, Kyle Daruwalla, Diego Gallo, Anttonella García, Joaquin Gonzalez, Harrison Grier, Jian-Zhong Guo, Adam Hantman, Xun Helen Hou, Sappir Izkovsky, Matthew Kaufman, Masashi Kondo, Masanori Matsuzaki, Tiziana Romani, Sohrab Salimian, Keisuke Sehara, Diego Serantes, Kelsey Tyssowski, International Brain Laboratory, Matthew R. Whiteway, Liam Paninski

## Abstract

Pose estimation from animal video is typically deployed one laboratory at a time: each group annotates its own frames, trains a dedicated model de novo, and estimates only the keypoints it labeled. A model built for one laboratory’s setup rarely works on another’s, which limits sharing, makes rigorous comparison and replication across studies difficult, and forces every laboratory to repeat the labor of labeling frames and training a model of its own. To address this gap for head-fixed mice, a widely used paradigm for systems neuroscience, we introduce Mighty Mouse, a pose estimation model trained on 14 independently annotated head-fixed mouse datasets whose 273,029 labeled keypoint observations across 25,906 frames are harmonized into a shared vocabulary of 42 body parts. Applied zero-shot to held-out datasets, Mighty Mouse is more accurate than existing pretrained models on the keypoints they share. With as few as 10 labeled frames from a new laboratory, our “anchored” low-rank adaptation (LoRA) approach closes much of the remaining gap to dedicated models trained on hundreds to thousands of frames while preserving the keypoints that laboratory never labeled. Across multiple experimental sessions from the International Brain Laboratory, the expanded keypoint set captured *>*40 dimensions of movement per session that could be reliably distinguished from tracking noise, compared with 6–8 for the previously available keypoints. Cross-correlations with neural firing revealed novel associations with whisker pad and mouth movements even after accounting for shared movement and existing behavioral signals. Both linear and nonlinear encoding models predicted neural activity on held-out trials more accurately on average using Mighty Mouse keypoints. By making annotations reusable across labs, Mighty Mouse allows researchers to recover previously unmeasured movements from existing videos and discover new associations between behavior and neural activity.

## 1 Introduction

Pose estimation turns video into quantitative movement measurements, enabling discovery of behavioral motifs (Hsu et al., 2021; Luxem et al., 2022) and links between behavior and neural activity (Markowitz et al., 2023; Weinreb et al., 2024). Established software packages (Mathis et al., 2018; Pereira et al., 2022; Biderman et al., 2024a; Aharon et al., 2026b) made this routine within a single lab: annotate a few hundred (or thousand) frames, train a model, estimate keypoints (Figure 2a). What is missing is transfer: models remain tied to one lab’s experimental setup, cameras and keypoint definitions, so changing any means starting over, without information accumulating across labs.

Our focus is head-fixed mice, a common setting for neural recordings in which the same camera can capture movements of the eyes, whiskers, mouth and paws. Which of these movements a lab measures depends on its experimental question. A reaching study may label individual digits, whereas a decision-making study may label the pupil and tongue. Existing pretrained models make it possible to reuse annotations across labs, but their coverage depends on which animals, views and body parts they were trained on. SuperAnimal (Ye et al., 2024), whose shared-vocabulary design we adopt, covers freely moving animals viewed from a distance, and Facemap (Syeda et al., 2024) covers closely-viewed head-fixed mice with a fixed and limited facial vocabulary, so a lab needing other keypoints still has to train its own model (Appendix I).

We therefore assembled a corpus of 14 head-fixed mouse datasets and harmonized their annotations onto a single 42-keypoint vocabulary across mouth, whisker pad, eyes, ears and paws. The datasets span spontaneous behavior, foraging, perceptual decision-making and forelimb reaching, and together contain 25,906 annotated frames carrying 273,029 labeled keypoint observations (Figure 1). The shared vocabulary lets us pool annotations for keypoints that several labs track while retaining those labeled by only one lab. On this corpus we train Mighty Mouse, a pose estimation model that predicts the full set of keypoints from a single image (Figure 2b,c).

**Figure 1:**
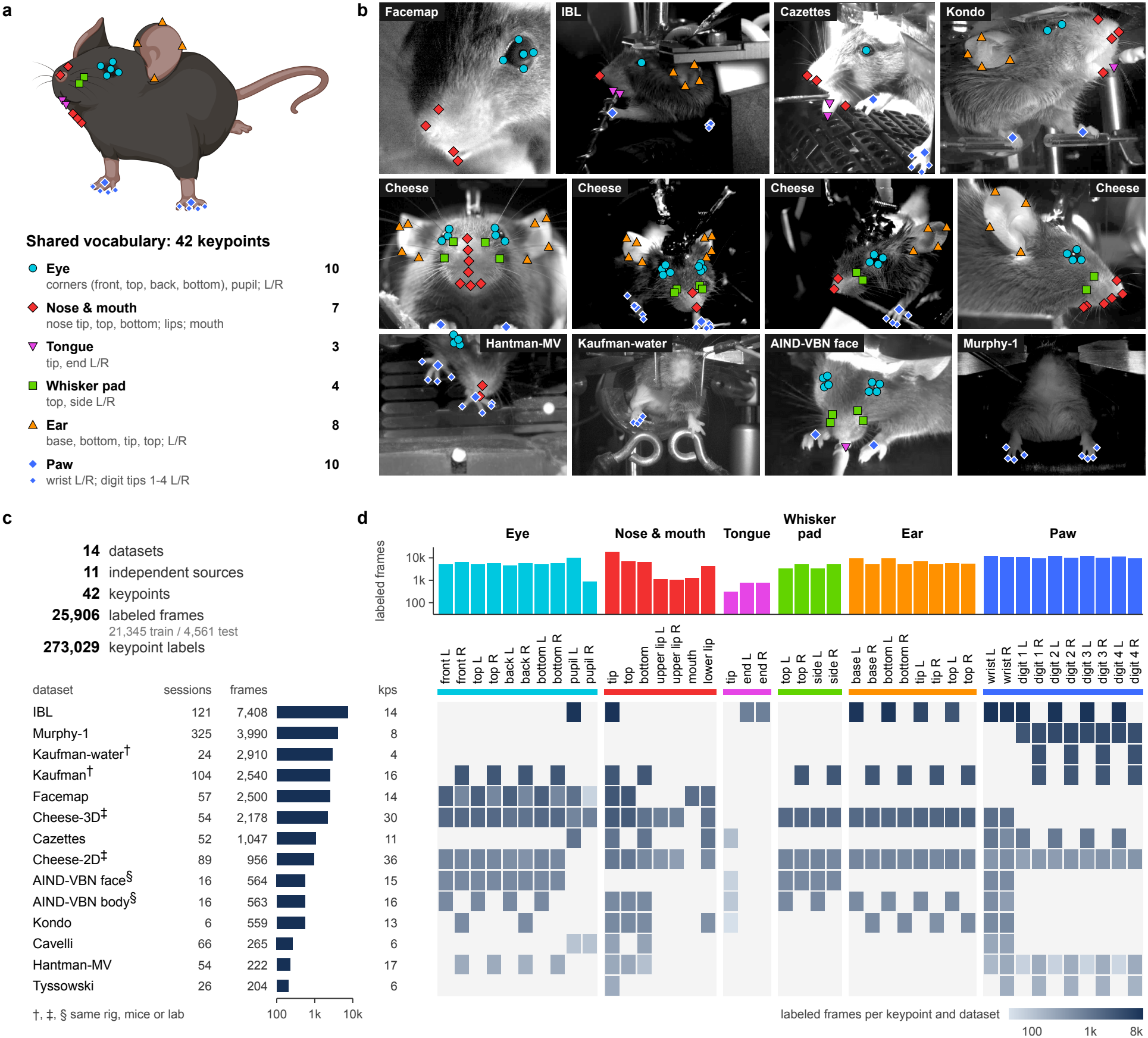
The Mighty Mouse corpus. **a,** The shared 42-keypoint vocabulary, grouped by body part, with the number of keypoints in each group. The schematic shows one side for illustration. Left and right members of each pair count as separate keypoints; Table 2 lists the full vocabulary. **b,** Example frames from nine data sources with their ground-truth labels, marked as in (a); Extended Data Fig. 1 shows every dataset and camera view. Images are cropped, brightened and contrast-enhanced for visibility. **c,** Corpus totals, and sessions, frames (train and test) and number of labeled keypoints per dataset. Datasets that share a rig, mice or lab (marked with ^†,‡,§^). **d,** Keypoint coverage. Number of labeled frames for each keypoint, summed across datasets (top) and shown by dataset in the same row order as (c) (bottom). Bar heights and heatmap shading use logarithmic scales.

A lab can apply Mighty Mouse directly to its own videos, then optionally adapt the base model to its own data using a small number of annotated frames on whichever subset of keypoints the lab cares about (Figures 2c,d and 3d). However, naive adaptation creates a blind spot: the lab’s annotations let it check accuracy on the keypoints it labeled, but the model also predicts keypoints inherited from other labs, and the lab has no labels to check those against. By withholding selected keypoints during adaptation, we show that standard adaptation approaches can improve tracking on the keypoints a lab annotates while degrading predictions for those it leaves unannotated. Our solution, Anchored LoRA, uses the original model’s predictions to preserve these inherited keypoints as the model learns from the new lab’s annotations (Figure 3b,c,e,f).

**Figure 2:**
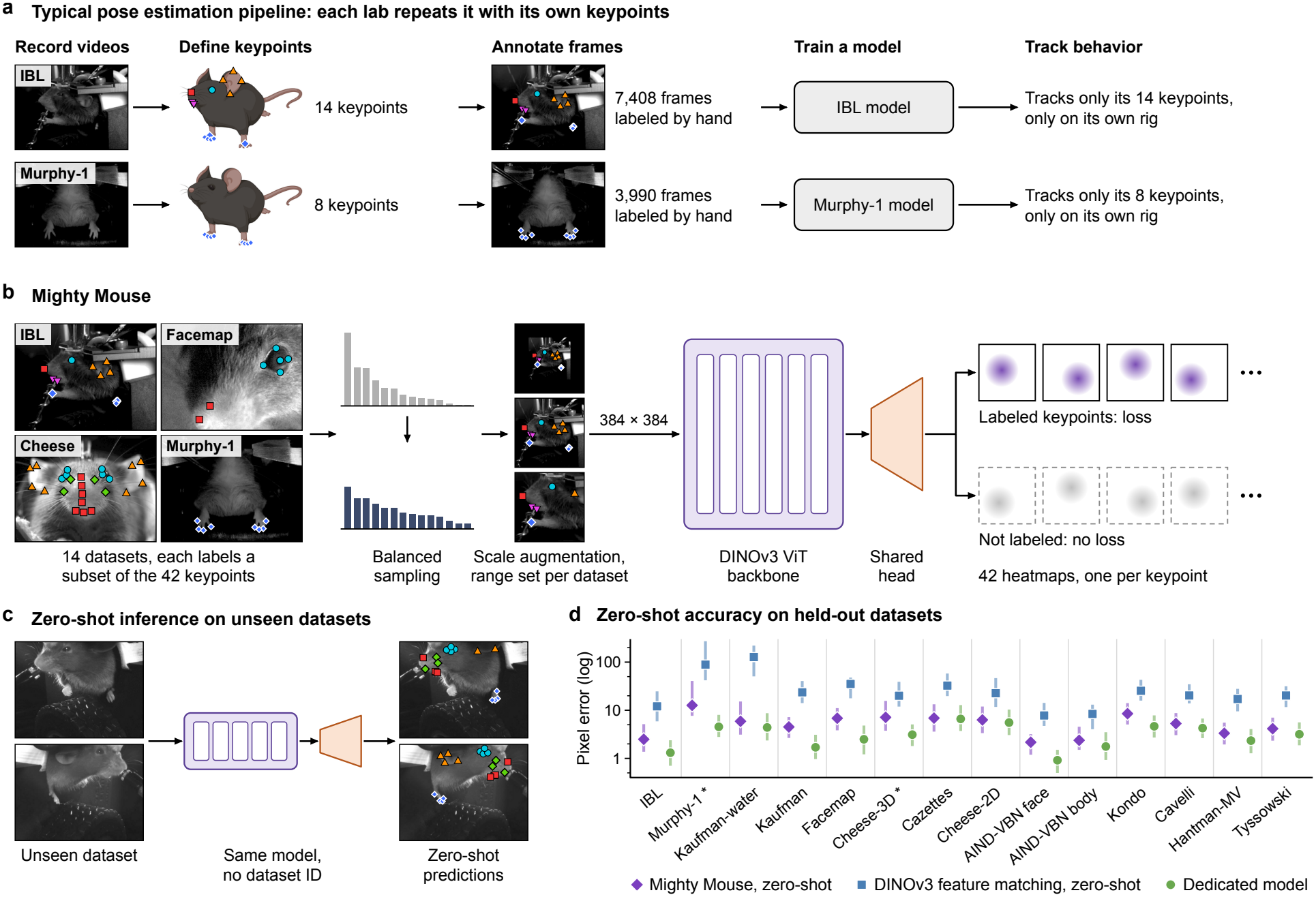
Mighty Mouse can support zero-shot tracking in new labs with a single shared model. **a,** In a typical pose estimation pipeline (two labs shown), each lab records videos on its own rig, labels its chosen keypoints in selected frames, and trains a dedicated model to track them. Annotations and models do not carry over between labs. **b,** Mighty Mouse is a shared pose estimation model for head-fixed mice that learns from annotations pooled across labs. Its DINOv3 ViT backbone predicts one heatmap for each of 42 keypoints. During training, each frame supervises only its labeled keypoints, smaller datasets are oversampled, and dataset-specific zoom ranges cover the range of apparent mouse sizes across the corpus (Table 4, Extended Data Fig. 4a,b). **c,** Mighty Mouse can support zero-shot tracking of all 42 keypoints in videos from a new lab without requiring a dataset identifier. **d,** On all 14 held-out datasets, zero-shot Mighty Mouse had lower median pixel error than DINOv3 feature matching, but higher error than models trained on the target lab’s annotations. Points show medians across annotated keypoints, and bars span the 25th–75th percentiles.

**Figure 3:**
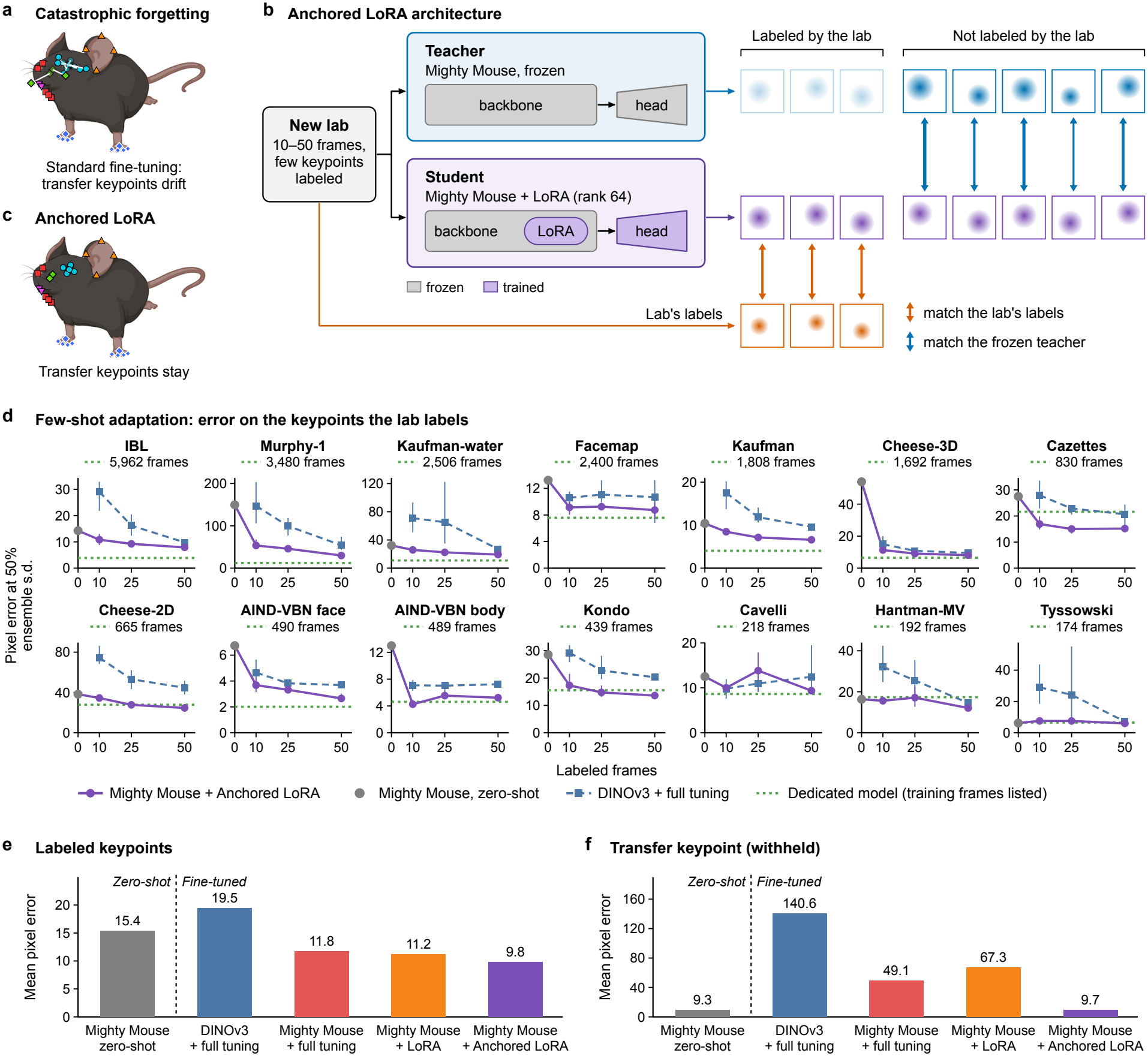
Anchored LoRA improves tracking of labeled keypoints while retaining accuracy on withheld keypoints. **a,** Standard fine-tuning on a lab’s labeled keypoints can cause predictions for unlabeled keypoints to drift from Mighty Mouse’s original predictions (schematic). **b,** Anchored LoRA: the frozen base model and the LoRA student see the same frames and emit all 42 channels. Annotated entries receive a ground-truth loss; unannotated entries on channels learned by the teacher receive confidence-weighted distillation (thicker arrows mark higher teacher confidence). **c,** With Anchored LoRA the transfer keypoints stay in place (schematic). **d,** Few-shot adaptation, one panel per dataset: pixel error over keypoints the target annotates, at the 50th-percentile ensemble-std operating point (Appendix B.4); *N* =0 is the base model. Per keypoint in Extended Data Fig. 12. **(e, f)** Mean pixel error over seventeen masked settings at *N* =10. Adapted models improve on the frozen base model for annotated keypoints (e); on withheld keypoints (f), Anchored LoRA remains near the base model. Per-setting results in Extended Data Fig. 10.

Preserving inherited keypoints lets a lab return to videos it has already collected and predict keypoints it never annotated. We demonstrate this on behavioral videos from the International Brain lab (IBL), where Mighty Mouse tracks movements of the ears, eye outlines and digits that were only partly predictable from IBL’s existing behavioral signals (Figure 4). Whisker pad and mouth movements remained associated with neural activity after accounting for those signals and for movement shared across body parts (Figure 5a,b). Both linear and nonlinear models predicted neural activity on held-out trials more accurately, on average, from Mighty Mouse keypoints than from existing IBL keypoints (Figure 5c,d). By bringing annotations from many labs into one adaptable model, Mighty Mouse gives each lab a broader set of movements it can measure in its own recordings and relate to neural activity.

**Figure 4:**
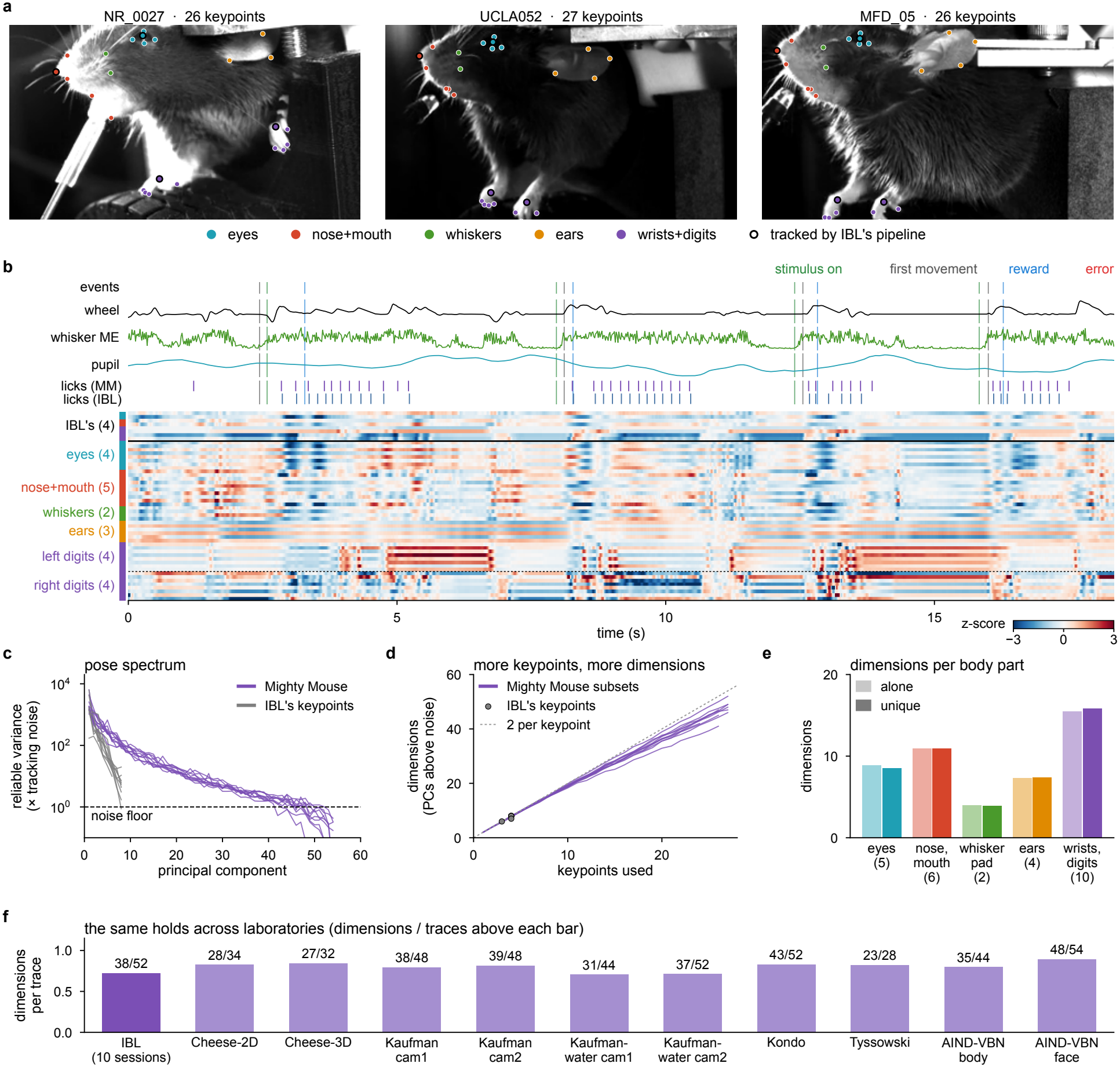
Mighty Mouse captures additional dimensions of movement in IBL videos. **a,** Left-camera frames from three IBL sessions. Colors indicate body parts and black rings mark keypoints tracked by IBL. **b,** Trial events, IBL signals, lick detections and Mighty Mouse traces across four trials in one session. Facial traces before removal of lick-related movement are shown in Extended Data Fig. 14. **c,** Reliable variance of each principal component relative to tracking noise, for all Mighty Mouse keypoints and the IBL subset. **d,** Dimensions above the noise floor against the number of keypoints (random subsets); gray, IBL’s keypoints. **e,** Dimensions recovered from each body part alone (light) and lost when it is omitted (dark). **f,** Dimensions per zero-shot coordinate trace in IBL and ten camera views from other labs.

**Figure 5:**
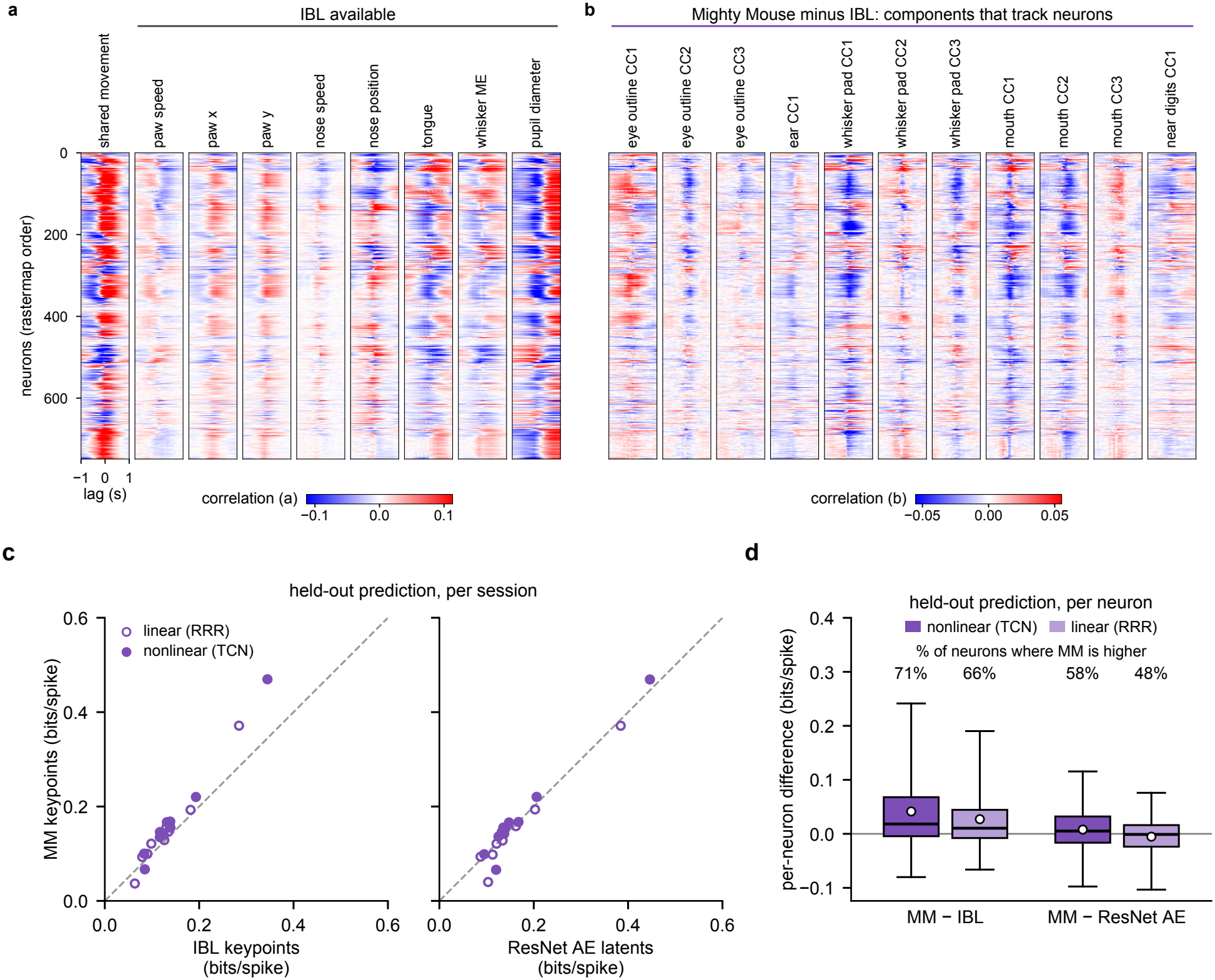
Mighty Mouse keypoints improve prediction of neural activity across IBL sessions. **a,** Cross-correlations of neuronal firing with shared movement and IBL behavioral signals in one session. Each row is one neuron. **b,** Cross-correlations for the same neurons with Mighty Mouse movement components after accounting for shared movement and IBL signals. Panels (a) and (b) use different color scales. **c,** Held-out neural prediction by session. Mighty Mouse keypoints (vertical axis) are compared with IBL keypoints (left) and ResNet-AE latents (right; horizontal axes), with all other inputs held fixed; filled, nonlinear model (TCN); open, linear model (RRR). The dashed line denotes equal performance. **d,** Per-neuron difference in bits per spike for the same comparisons. Positive values favor Mighty Mouse keypoints; labels report the percentage of neurons for which Mighty Mouse is higher, separately for TCN (dark purple) and RRR (light purple).

## 2 Methods

Our framework has two components: Mighty Mouse, a base model trained once on the pooled corpus, and Anchored LoRA, which adapts the resulting checkpoint to a target lab’s own annotations on a subset of the keypoints, while preserving predictions on keypoints the lab never labeled. This adaptation process only requires the lab’s annotated frames and no access to the original corpus.

We combined 14 published and unpublished datasets of head-fixed mice and mapped their annotations to a shared vocabulary of 42 anatomical keypoints (Fig. 1a). In many datasets we removed dataset-specific keypoints with no anatomical counterpart in this vocabulary, such as lick spouts. We also added our own manual annotations where early versions of the model performed poorly, such as the fingertips in the IBL dataset, and adjusted existing labels in some datasets to improve consistency across the corpus (Appendix A.2). Figure 1b shows example frames with their annotations, with examples from every dataset and camera view in Extended Data Fig. 1 and Supplementary Video 1. The corpus comprises 25,906 annotated frames across 1,010 sessions (Fig. 1c and Table 1). The 21,345 training frames and 4,561 test frames came from disjoint sessions within each dataset, and disjoint subjects when possible. Individual datasets contributed between 174 and 5,962 training frames and covered between 4 and 36 keypoints (Fig. 1c). Across the corpus, the 273,029 labeled keypoint observations were unevenly distributed across body parts, and no keypoint was labeled in all 14 datasets (Fig. 1d, Table 2, and Appendix A.1). To characterize the viewpoints represented across datasets, we estimated each camera’s viewing direction relative to the mouse. Clustering these directions at a 20*^◦^* threshold yielded 13 viewpoint groups, eight of which included cameras from more than one dataset (Extended Data Fig. 2 and Appendix A.4).

### 2.1 The Mighty Mouse base model

Mighty Mouse is a pose estimation model trained jointly on head-fixed mouse datasets to predict a shared vocabulary of 42 keypoints (Fig. 2b). We pooled all training frames from the source datasets, each frame carrying annotations for a subset of the 42 keypoints. Differences in dataset size and keypoint coverage motivate two design choices: how the datasets share output channels, and how frequently each dataset is sampled. During training, we gave datasets with fewer labeled keypoint observations a larger share of supervision than they would receive by sampling frames uniformly (Table 3). We then augmented each frame using a dataset-specific zoom range to account for differences in apparent animal size (Appendix B.2; Extended Data Fig. 4a). A DINOv3 ViT-B backbone (Siméoni et al., 2025) processed each image resized to 384 × 384 pixels, and a shared head upsampled its spatial features to produce one heatmap per keypoint (Newell et al., 2016; Xiao et al., 2018; Sun et al., 2019; Xu et al., 2022). Annotations of the same body part thus supervised the same output channel across datasets. Each keypoint was supervised with a heatmap target (a Gaussian at the annotated position if visible, uniform if occluded), and keypoints a dataset did not annotate contributed no loss. A shared head performed comparably to dataset-specific heads while needing no dataset identity at inference (Extended Data Fig. 3).

Because Mighty Mouse uses a shared head, it predicts all 42 keypoints from an image alone, without a dataset identifier (Supplementary Video 2). A new lab can therefore apply the model directly to its frames before any fine-tuning (zero-shot inference, Fig. 2c). To simulate adoption by an unseen lab, we trained a leave-one-out (LOO) base model for each target dataset, withholding that dataset from training. We evaluated the LOO model directly on the held-out dataset and used the same checkpoint to initialize adaptation to that lab.

### 2.2 Adapting the base model to new data with Anchored LoRA

Anchored LoRA adapts a pretrained Mighty Mouse checkpoint using Low-Rank Adaptation (LoRA) (Hu et al., 2021) and a heatmap distillation objective (Hinton et al., 2015; Li et al., 2018). LoRA freezes a pretrained weight matrix and learns an additive low-rank update (Appendix E). We apply rank-64 updates to the attention and MLP projections of the DINOv3 ViT-B backbone and train the 42-channel heatmap head (Appendix F.1). A new lab’s annotations constrain only the keypoints it labels; nothing in the loss constrains the other keypoint predictions, so updating the shared parameters can change their predictions even as the loss on annotated keypoints decreases (Fig. 3a). *Anchored* LoRA supplies the missing constraint: keypoints the lab has not annotated should keep the predictions the original model made. To enforce this, we keep a frozen copy of the original checkpoint (the “teacher”) alongside the model being adapted (the “student”), and both receive the same augmented frames. Where a frame has an annotation, the student is trained to match it; where a keypoint is unannotated in a frame but was learned by the base model, the student is trained to match the teacher’s heatmap, which anchors that prediction in place (Fig. 3b).

When minimizing this mixed objective we update only the low-rank adapters and the heatmap head. To test adaptation performance using a small number of labels (“few-shot” experiments), we use 10, 25 or 50 annotated frames (Appendix F.1). Because the frozen teacher supplies the targets for unlabeled keypoints in one (gradient-free) forward pass per training step, adaptation does not require the original training corpus (Algorithm 1). At inference, the adapted model alone predicts the full keypoint vocabulary (Fig. 3c).

## 3 Results

### 3.1 Zero-shot performance on held-out datasets

A lab can apply Mighty Mouse directly to its videos before annotating any frames for training (“zero-shot” predictions: Fig. 2c; Extended Data Fig. 5; Supplementary Videos 3, 4). Zero-shot Mighty Mouse had lower median pixel error than DINOv3 feature matching on across all annotated keypoints on every held-out dataset (Appendix E.1). Dedicated models trained on the target lab’s full annotations remained more accurate, although the gap varied across datasets (Fig. 2d). Across the 14 datasets, confidence and error were anti-correlated, i.e., higher-confidence zero-shot predictions had lower median error (Extended Data Fig. 6a). Confidence was generally lower for keypoints marked as occluded, although the model sometimes plausibly localized partially hidden facial body parts and occasionally assigned high confidence to misplaced paws (Extended Data Fig. 6b–d).

Performance in deep learning often improves with model and data size (Kaplan et al., 2020; Zhai et al., 2022), and we saw both effects here. With the backbone fixed at ViT-B, pooling more source datasets generally improved zero-shot accuracy and the consistency of predictions across camera views on the held-out multi-view datasets (Extended Data Fig. 7a,b and Appendix C). Increasing the backbone size from ViT-S (*∼*21M parameters) to ViT-B (*∼*86M) reduced zero-shot error on all datasets examined, while moving to ViT-L (*∼*300M) yielded smaller and less consistent gains (Extended Data Fig. 7c). We therefore chose ViT-B for its accuracy and faster inference time relative to ViT-L (Appendix C).

To compare zero-shot performance with existing animal pose foundation models—Facemap (Syeda et al., 2024) and SuperAnimal (Ye et al., 2024)—we evaluated body parts shared between Mighty Mouse and each model. These models were designed with somewhat different goals than ours (Facemap targets the mouse face but has no coverage for body, paw or digit keypoints; SuperAnimal targets broad cross-species coverage), so we include these comparisons to show where Mighty Mouse stands relative to the best available alternatives rather than to suggest these models fall short of their intended use. On Facemap’s own test set the two models were equally accurate (Extended Data Fig. 8a). Across six held-out datasets with side-view cameras, Mighty Mouse had lower median pixel error than Facemap for most dataset–keypoint pairs (Extended Data Fig. 8c,d and Appendix D.1). Mighty Mouse also had lower median error than SuperAnimal-Quadruped on all twelve datasets with comparable body parts (Extended Data Fig. 9b and Appendix D.2).

### 3.2 Adaptation on keypoints the lab annotates

The gap between zero-shot Mighty Mouse and dedicated models motivates a practical question: how much can a lab gain by annotating a few frames of its own? Relative to the base model, keypoints can fall into three classes. *Supported* keypoints are those the lab annotates and the base model already learned from other datasets; *new* keypoints are those the lab annotates but the base model never learned; and *transfer* keypoints are those the lab does not annotate but the base model learned from other datasets. Adaptation should improve predictions for supported keypoints, learn the new ones and preserve the transfer predictions.

We compare four ways to use a lab’s annotated frames. *DINOv3 + full tuning* (what we have also referred to as a “dedicated model”) uses the same DINOv3 ViT-B backbone architecture as Mighty Mouse, but initialized with the off-the-shelf weights (Section 2.1). We add a new heatmap head and train the model on the lab’s annotated frames alone. The other three methods start from the same leave-one-out Mighty Mouse checkpoint. *Full tuning* updates all model weights, while *LoRA* trains only the low-rank adapters and the heatmap head. *Anchored LoRA* trains the same parameters as LoRA and uses the frozen base model’s heatmaps to constrain predictions for transfer keypoints (Section 2.2). We give all four methods the same sets of 10, 25 or 50 annotated frames and use a common training schedule (Appendix F.1). We first compare their accuracy on the keypoints the lab annotates, including both supported and new keypoints.

With 10 annotated frames, adaptation closed much of the gap between zero-shot Mighty Mouse and a dedicated model on the lab’s annotated keypoints. With 50 frames, adapted models approached dedicated-model accuracy on several datasets (Fig. 3d; Extended Data Fig. 12). At all three annotation budgets, Mighty Mouse initialization yielded lower pixel error than DINOv3 initialization on most datasets. These gains describe what a lab can measure with its own labels; the remaining question is whether adaptation preserves the keypoints the lab inherits from the base model.

### 3.3 Adaptation on keypoints the lab does not annotate

A lab cannot measure accuracy on keypoints it never annotates. To study whether adaptation preserves such keypoints, we use a masked-label protocol: for a keypoint the target dataset does annotate, we withhold its training annotations, adapt on the remaining ones, and score the withheld keypoint against its held-out test labels. The withheld keypoint thus experiences adaptation like an unannotated one, but its accuracy can still be measured. We applied this protocol in 17 settings across eight datasets, each pairing a target dataset with a keypoint or group of keypoints that at least one source dataset also annotated, so that the base model had learned it. In every setting, all methods used the same three independently sampled sets of *N* = 10 frames (Extended Data Fig. 10 and Appendix F.2).

Full tuning and LoRA improved tracking on the keypoints that remained annotated (Fig. 3e), yet both could degrade predictions for keypoints whose labels were withheld, in some cases losing them entirely (Fig. 3f, Extended Data Fig. 10a, and Supplementary Video 5). The same failure occurs without masking. Murphy-1 never annotated the pupil, so its pupil prediction is inherited entirely from other datasets. The frozen model placed it on the eye, but after adaptation to the lab’s annotated keypoints, both full tuning and LoRA moved the prediction off the eye (Extended Data Fig. 11). An evaluation restricted to the lab’s annotations would miss this loss.

Across the same masking settings, our Anchored LoRA approach improved tracking on the keypoints that remained annotated (Fig. 3e) while keeping withheld-keypoint error close to that of the frozen base model (Fig. 3f and Extended Data Fig. 11). The accuracy retained through anchoring therefore depends on the quality of the base model’s predictions (Extended Data Fig. 10a).

We compared Anchored LoRA with SuperAnimal’s confidence-gated pseudo-label replay under the masked-label protocol (Appendix E.1). Replay uses teacher predictions above a fixed confidence threshold as training labels during full fine-tuning. Anchored LoRA weights the teacher’s heatmaps continuously by confidence (therefore requiring no threshold hyperparameter) and updates only the low-rank adapters and heatmap head. Anchored LoRA achieved lower mean pixel error on withheld keypoints in 10 of 17 settings and on supported keypoints in 16 of 17 settings (Extended Data Fig. 10b,c). On withheld keypoints, replay had lower error in six settings, with one tie at the reported precision.

### 3.4 Adaptation with large labeled datasets

Some labs adopting Mighty Mouse already have a substantial set of labeled frames. For these labs, the practical question is how adapting Mighty Mouse compares with training a dedicated model on the same annotations. Across all 14 datasets, Anchored LoRA achieved comparable or lower median pixel error on the keypoints each lab annotated, with lower mean error on 10 datasets (Extended Data Fig. 13a,b). The adapted model also predicts transfer keypoints learned from other datasets, giving the lab access to keypoints it never annotated.

### 3.5 Mighty Mouse extracts additional behavioral signals from International Brain Lab data

Inherited keypoints from Mighty Mouse let a lab measure pose beyond its original annotations in videos it has already collected. To provide an example of this, we turn to recordings from the International Brain Lab (IBL). The existing IBL data already contained annotations for paws, nose, pupil and tongue, but did not include fingertips, ears, whisker pad, and other body parts in Mighty Mouse’s 42-keypoint vocabulary (IBL et al., 2022; Fig. 4a).

To test what these keypoints add to IBL’s behavioral measurements, we adapted the IBL leave-one-out model with Anchored LoRA on all available annotated IBL training frames using three seeds. We applied the models to left-camera videos from ten sessions, combining predictions for eye, ear and paw body parts with ensemble Kalman smoothing (Biderman et al., 2024a; Aharon et al., 2026b) and averaging predictions across seeds for the remaining keypoints (Appendix G and Supplementary Videos 6, 7).

Several body parts can move together (Fig. 4b; Extended Data Fig. 14), so we counted principal components whose variance exceeded the tracking noise estimated from disagreement between seeds. Across the ten sessions, the expanded keypoint set captured 42–51 movement dimensions per session, compared with 6–8 for IBL’s existing keypoints (Fig. 4c). The count grew as keypoints were added (Fig. 4d), and each body-part group contributed dimensions beyond those captured by the remaining groups (Fig. 4e). A separate comparison using the base model trained on all datasets found similar numbers of dimensions per trace in IBL and ten camera views from other labs (Fig. 4f). The expanded keypoint set also retained more of the animal’s appearance: a decoder reconstructing video frames from keypoints alone had 9.2% lower error on held-out frames with the 42 Mighty Mouse keypoints than with 11 existing IBL keypoints (Extended Data Fig. 15).

### 3.6 Relating Mighty Mouse keypoints to neural activity

The additional movements captured by Mighty Mouse were also associated with neural activity. In an example IBL session, neuronal firing varied with the behavioral signals IBL already measures (Fig. 5a). After accounting for those signals, fluctuations in additional Mighty Mouse keypoints from the whisker pad, mouth and digits remained correlated with activity in the recorded population (Fig. 5b). Across the ten sessions, residual whisker pad and mouth movements had the strongest associations with neural population activity, with median held-out canonical correlations of 0.38 and 0.32, respectively (Appendix G.2).

Neural encoding provides a framework for quantifying the extent to which behavioral representations explain neural activity (Stringer et al., 2019; Musall et al., 2019; Syeda et al., 2024; Wang et al., 2026c). To assess whether Mighty Mouse keypoints capture additional information relevant to neural activity, we compare the sparse set of keypoints provided by IBL, the dense set of keypoints predicted by Mighty Mouse, and latents from an unsupervised autoencoder (Batty et al., 2019; Wang et al., 2026c) (Appendix G.3). For each session, we train a linear reduced-rank regression (RRR) model (Stringer et al., 2019) and a nonlinear temporal convolutional network (TCN) model (Syeda et al., 2024). Using both models tests whether the result is consistent across model classes (Appendix G.4). We evaluate held-out prediction performance using bits per spike (BPS), with higher values indicating more accurate neural prediction (Pei et al., 2021). Models using Mighty Mouse keypoints achieve higher BPS than models using IBL keypoints in 8 of 10 sessions spanning 8,821 neurons. Mighty Mouse keypoints performed comparably to the autoencoder latents at both the session and neuron levels (Fig. 5c,d), suggesting that they come closer to describing all of the neurally-relevant behavior in the video, though likely some remains.

## 4 Discussion

We assembled a corpus of 14 head-fixed mouse datasets spanning a wide range of camera views, and trained Mighty Mouse, a pose foundation model that performs reasonably well zero-shot on datasets it has not seen. We also introduced Anchored LoRA, which lets a new lab improve the keypoints it cares about using a small number of its own annotated frames, while retaining the base model’s accuracy on the inherited keypoints it does not label. Applied to existing IBL videos, these keypoints augmented IBL’s sparse keypoint set: they described a larger subspace of movements, and this in turn predicted more neural activity.

Mighty Mouse has several limitations. Zero-shot accuracy is probably not yet sufficient for out-of-the-box tracking in many applications, and dedicated models trained on a large number of the lab’s own annotations remain more accurate (Fig. 2d). Fingertips, especially on the paw furthest from the camera, remain challenging. The keypoint vocabulary could also be expanded: it has no points on the arms beyond the paws and fingertips (no elbows or shoulders), no rear paws, and a single point at the center of the pupil rather than a measure of pupil diameter. In addition, the corpus contains few labels for body parts viewed from below.

The most direct remedy is to scale the corpus to more datasets with greater diversity in camera views, recording conditions, animals, and behaviors. Broader coverage could improve transfer to unfamiliar setups and strengthen supervision for keypoints currently represented in only a few datasets, consistent with the gains we saw from pooling more datasets (Extended Data Fig. 7a). Because Anchored LoRA preserves rather than relearns inherited keypoints, their accuracy is bounded by that of the base model. We therefore also aim to use unlabeled videos during fine-tuning to improve inherited keypoints beyond their zero-shot accuracy.

Mighty Mouse already starts from a pretrained backbone (DINOv3), and pretraining is known to improve downstream performance across computer vision (Kornblith et al., 2019; Kolesnikov et al., 2020) and in animal pose estimation (Mathis et al., 2021). Self-supervised pretraining on unlabeled experimental video has also been shown to improve pose estimation on individual datasets (Wang et al., 2026a; Wang et al., 2026b). We intend to explore self-supervised pretraining to initialize Mighty Mouse from even better starting weights.

An important direction for future work is extending the model to the full body and to freely moving mice, which would make it useful to many more labs. Many such datasets exist, both unpublished and published (Hu et al., 2023; Ye et al., 2024; Ke et al., 2026; Zhao et al., 2026). Gathering them into a single mouse foundation model that performs both coarse full-body pose estimation and high-resolution facial tracking could move the field away from bespoke datasets and models, and toward foundation models that accelerate behavioral and systems neuroscience.

We view the Mighty Mouse corpus and subsequent base model as evolving resources that will improve over time; readers interested in contributing their data to this effort should contact the corresponding authors.

## Data Availability

The labeled corpus, comprising the frames, their keypoint labels mapped to the shared 42-keypoint vocabulary, and the train/test splits, will be released upon publication. Each of the 14 source datasets (Table 1) will be released under the terms set by its data collectors.

## Code Availability

Code for preprocessing the source datasets and mapping their annotations to the shared keypoint vocabulary is available at https://github.com/paninski-lab/mighty-mouse. Training code, including multi-dataset training, is part of Lightning Pose (https://github.com/paninski-lab/lightning-pose); instructions are at https://lightning-pose.readthedocs.io/en/latest/source/user_guide_advanced/multi_dataset_training.html.

## Model Availability

Pretrained Mighty Mouse models (mightymouse-v14-base and mightymouse-v14-small) are available on Hugging Face (https://huggingface.co/collections/paninski-lab/mighty-mouse-models) under the CC-BY-NC 4.0 license. Instructions for zero-shot inference and few-shot adaptation are at https://lightning-pose.readthedocs.io/en/latest/source/mighty_mouse.html.

## Acknowledgments

We thank Hilda Azimi for providing valuable feedback on early versions of the model, and Sharmishtaa Seshamani for facilitating the sharing of data from the Allen Institute. This work was supported by the following grants: Allen Institute (SA, CB); CSIC equipment 2024 III_ID#24 and CSIC-i+D 22520240100405U (MC, DG, AG, TR, DS); European Research Council Starting Grant 101163107 (FC); Gatsby Charitable Foundation GAT3708 (LA, MRW, LP); Human Frontier Science Program LT0030/2022-L3 (KC); JSPS KAKENHI JP22H05154 and JP22H05160 (MM); NIH 1R50 NS145433 (MRW), K99 NS133031 (KT), R01 NS118030 (AH), R01 NS121535 (MK), T32 NS121763 (HG), and U19 NS123716 (IBL, MRW, LP); NSF 1707398 (LA, MRW, LP) and NSF NCS 1835390 (MK); the National Science Foundation and DoD OUSD (R&E) under Cooperative Agreement DBI-2229929 (The NSF AI Institute for Artificial and Natural Intelligence) (LP); Pew Charitable Trusts (JG); Simons Foundation 543023 (IBL, MRW, LP), 876393SPI (MK), and 969875 (FC); Wellcome Trust 216324 (IBL); Zuckerman Institute Team Science (MRW).

## Supplementary Material

### A Datasets

The Mighty Mouse corpus combines 14 datasets of head-fixed mice, recorded in settings that range from spontaneous behavior to perceptual decision-making tasks to forelimb reaching; Table 1 gives each dataset’s setting, source, frames, sessions and keypoints. This appendix describes the corpus as a whole (Appendix A.1), how its labels were obtained (Appendix A.2), how the corpus was constructed from the source datasets (Appendix A.3), and its camera viewpoints (Appendix A.4). Frame counts include training and test frames. Keypoint names refer to the shared vocabulary (Table 2); source keypoints with no counterpart in it are not used. As in Table 1, each camera of a multi-camera recording is counted as its own session.

#### A.1 Corpus composition

In total the corpus has 25,906 frames from 1,010 sessions, carrying 273,029 labeled keypoint observations. Table 1 reports the size and session structure of each source dataset, and Table 2 gives the coverage of the 42-keypoint vocabulary across them. Three properties of the corpus are relevant to the rest of the paper. First, the annotation sets are heterogeneous in size as well as in composition, ranging from 4 keypoints on Kaufman-water to 36 on Cheese-2D, and from 174 training frames on Tyssowski to 5,962 on IBL. We therefore base dataset sampling on the number of labeled-keypoint observations and use temperature scaling to partially rebalance supervision toward smaller datasets without equalizing their contributions (Appendix B.1). Second, coverage is sparse and uneven: no keypoint is annotated by all fourteen datasets (nose_tip, the most widely annotated, by 11), while three keypoints are annotated by exactly one, so most channels are supervised by only a minority of the corpus. Third, the transfer partition studied in Section 3.3 follows directly from Table 2: a keypoint annotated by some datasets but not by a given target is inherited by that target and cannot be evaluated from its own labels.

**Table 1:** Corpus composition. Recording setting (task or behaviour), source, frame and session counts per dataset and the size of each dataset’s keypoint set. Each camera of a multi-camera recording is counted as its own session. *Direct* is the number of keypoints the dataset annotates in the training split; *trainable* adds the lateral partners that horizontal-flip augmentation supervises without direct annotation; *eval* is the number annotated in the held-out test split. Train and test sessions are disjoint for every dataset. *^†^*The “Cheese-2D” dataset is derived from the original keypoint labels from Daruwalla et al., 2026; “Cheese-3D” is a secondary dataset that we constructed from simultaneously-recorded frames from a different rig, with annotations initialized by pseudo-labels from early versions of the Mighty Mouse model and then human-validated.

|  |  |  | Train |  | Test |  | Keypoints |  |  |
| Dataset | Setting | Source | frames | sess. | frames | sess. | direct | train. | eval |
|---|---|---|---|---|---|---|---|---|---|
| Facemap | spontaneous | Syeda et al., 2024 | 2,400 | 53 | 100 | 4 | 14 | 14 | 9 |
| IBL | decision-making | IBL et al., 2025 | 5,962 | 102 | 1,446 | 19 | 14 | 23 | 14 |
| Cheese-2D<sup>†</sup> | facial movement | Daruwalla et al., 2026 | 665 | 59 | 291 | 30 | 36 | 36 | 36 |
| Cazettes | foraging | Cazettes et al., 2025 | 830 | 41 | 217 | 11 | 11 | 16 | 11 |
| Kondo | lever pull | Kondo et al., 2025 | 439 | 5 | 120 | 1 | 13 | 19 | 13 |
| Hantman-MV | reach-to-grab | unpublished | 192 | 50 | 30 | 4 | 17 | 21 | 17 |
| Cheese-3D<sup>†</sup> | facial movement | Daruwalla et al., 2026 | 1,692 | 42 | 486 | 12 | 30 | 30 | 30 |
| Kaufman | reaching | Salimian et al., 2026 | 1,808 | 70 | 732 | 34 | 16 | 30 | 16 |
| AIND-VBN body | change detection | Allen Institute for Brain Science, 2022 | 489 | 14 | 74 | 2 | 16 | 26 | 16 |
| AIND-VBN face | change detection | Allen Institute for Brain Science, 2022 | 490 | 14 | 74 | 2 | 15 | 15 | 15 |
| Cavelli | spontaneous | unpublished | 218 | 52 | 47 | 14 | 6 | 6 | 6 |
| Tyssowski | reach-to-grab | Tyssowski et al., 2025 | 174 | 20 | 30 | 6 | 6 | 11 | 6 |
| Kaufman-water | reaching | Grier et al., 2026 | 2,506 | 20 | 404 | 4 | 4 | 8 | 4 |
| Murphy-1 | reaching | unpublished | 3,480 | 291 | 510 | 34 | 8 | 8 | 8 |
| **total** |  |  | **21,345** | **833** | **4,561** | **177** | **42 canonical** |  |  |

**Table 2:** Keypoint class by dataset. S: supported, annotated by the target and at least one source dataset; N: new, annotated only by the target; T: transfer, annotated by a source but not the target. Far-right column *a* counts datasets with direct annotations (of 14). These classes are defined relative to the corresponding leave-one-out model; Cheese-2D and Cheese-3D share one leave-both-out model, so keypoints annotated only by these two datasets (upperlip) are new for both.

| Keypoint | Facemap | IBL | Cheese-2D | Cazettes | Kondo | Hantman-MV | Cheese-3D | Kaufman | AIND-VBN body | AIND-VBN face | Cavelli | Tyssowski | Kaufman-water | Murphy-1 | *a* |
|---|---|---|---|---|---|---|---|---|---|---|---|---|---|---|---|
| *Eye* |  |  |  |  |  |  |  |  |  |  |  |  |  |  |  |
| eye_back_left | S | T | S | T | T | T | S | T | S | S | T | T | T | T | 5 |
| eye_back_right | S | T | S | T | S | S | S | S | T | S | T | T | T | T | 7 |
| eye_bottom_left | S | T | S | T | T | T | S | T | S | S | T | T | T | T | 5 |
| eye_bottom_right | S | T | S | T | T | S | S | S | T | S | T | T | T | T | 6 |
| eye_front_left | S | T | S | T | T | T | S | T | S | S | T | T | T | T | 5 |
| eye_front_right | S | T | S | T | S | S | S | S | T | S | T | T | T | T | 7 |
| eye_top_left | S | T | S | T | T | T | S | T | S | S | T | T | T | T | 5 |
| eye_top_right | S | T | S | T | T | S | S | S | T | S | T | T | T | T | 6 |
| pupil_center_left | S | S | T | S | T | T | S | T | T | T | S | T | T | T | 5 |
| pupil_center_right | S | T | T | T | T | T | S | T | T | T | S | T | T | T | 3 |
| *Nose and mouth* |  |  |  |  |  |  |  |  |  |  |  |  |  |  |  |
| nose_tip | S | S | S | S | S | S | S | S | S | T | S | S | T | T | 11 |
| nose_top | S | T | S | T | S | S | S | T | S | T | T | T | T | T | 6 |
| nose_bottom | T | T | S | S | S | S | S | S | S | T | S | T | T | T | 8 |
| mouth | N | T | T | T | T | T | T | T | T | T | T | T | T | T | 1 |
| lowerlip | S | T | S | S | S | T | S | T | T | T | T | T | T | T | 5 |
| upperlip_left | T | T | N | T | T | T | N | T | T | T | T | T | T | T | 2 |
| upperlip_right | T | T | N | T | T | T | N | T | T | T | T | T | T | T | 2 |
| *Tongue* |  |  |  |  |  |  |  |  |  |  |  |  |  |  |  |
| tongue_tip | T | T | T | S | S | T | T | T | S | S | T | T | T | T | 4 |
| tongue_end_left | T | N | T | T | T | T | T | T | T | T | T | T | T | T | 1 |
| tongue_end_right | T | N | T | T | T | T | T | T | T | T | T | T | T | T | 1 |
| *Whiskers* |  |  |  |  |  |  |  |  |  |  |  |  |  |  |  |
| pad_top_left | T | T | S | T | T | T | S | T | S | S | T | T | T | T | 4 |
| pad_top_right | T | T | S | T | T | T | S | S | T | S | T | T | T | T | 4 |
| pad_side_left | T | T | S | T | T | T | S | T | S | S | T | T | T | T | 4 |
| pad_side_right | T | T | S | T | T | T | S | S | T | S | T | T | T | T | 4 |
| *Ears* |  |  |  |  |  |  |  |  |  |  |  |  |  |  |  |
| ear_top_left | T | S | S | T | T | T | S | T | S | T | T | T | T | T | 4 |
| ear_top_right | T | T | S | T | S | T | S | S | T | T | T | T | T | T | 4 |
| ear_tip_left | T | S | S | T | T | T | S | T | S | T | T | T | T | T | 4 |
| ear_tip_right | T | T | S | T | S | T | S | S | T | T | T | T | T | T | 4 |
| ear_bottom_left | T | S | S | T | T | T | S | T | S | T | T | T | T | T | 4 |
| ear_bottom_right | T | T | S | T | S | T | S | S | T | T | T | T | T | T | 4 |
| ear_base_left | T | S | S | T | T | T | S | T | S | T | T | T | T | T | 4 |
| ear_base_right | T | T | S | T | S | T | S | S | T | T | T | T | T | T | 4 |
| *Forelimb* |  |  |  |  |  |  |  |  |  |  |  |  |  |  |  |
| wrist_left | T | S | S | S | S | S | S | T | S | S | S | T | T | T | 9 |
| wrist_right | T | S | S | S | S | S | S | T | S | S | S | S | T | T | 10 |
| *Digits* |  |  |  |  |  |  |  |  |  |  |  |  |  |  |  |
| d1_tip_left | T | S | S | S | T | S | T | T | T | T | T | T | T | S | 5 |
| d1_tip_right | T | T | S | T | T | S | T | S | T | T | T | S | S | S | 6 |
| d2_tip_left | T | S | S | S | T | S | T | T | T | T | T | T | T | S | 5 |
| d2_tip_right | T | T | S | T | T | S | T | S | T | T | T | S | S | S | 6 |
| d3_tip_left | T | S | S | S | T | S | T | T | T | T | T | T | T | S | 5 |
| d3_tip_right | T | T | S | T | T | S | T | S | T | T | T | S | S | S | 6 |
| d4_tip_left | T | S | S | S | T | S | T | T | T | T | T | T | T | S | 5 |
| d4_tip_right | T | T | S | T | T | S | T | S | T | T | T | S | S | S | 6 |

**Extended Data Fig. 1:**
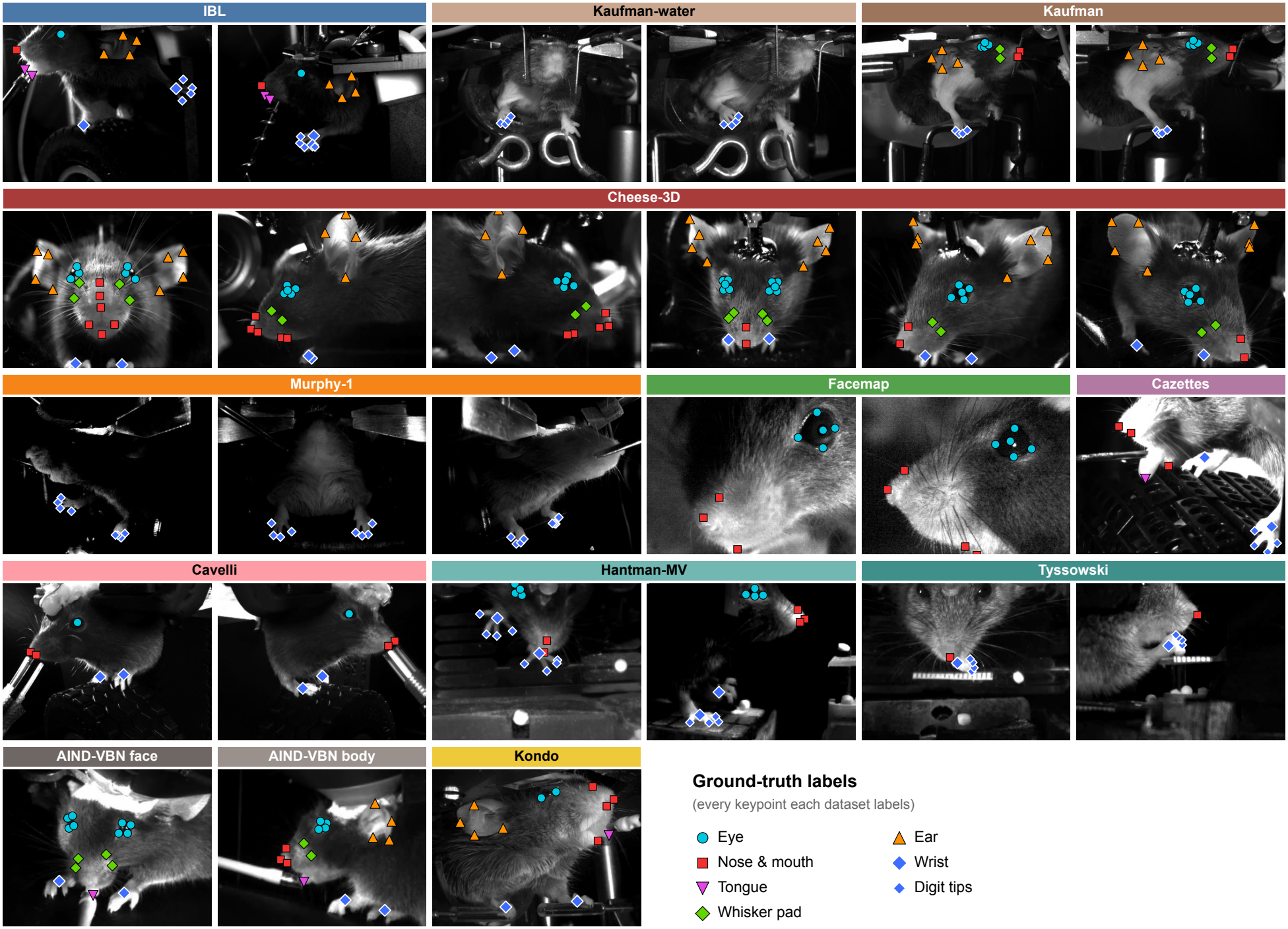
Example frames from every dataset. One frame per camera view for each dataset, with all of its ground truth labels, marked as in Fig. 1a; for each view, the frame with the most labeled keypoints is shown. Cheese-2D and Cheese-3D share one rig and its six camera views, and Cheese-3D represents both. Images are cropped and brightened for visibility.

#### A.2 Label acquisition

We started from the labels each data collector sent us and modified them in three ways to map them onto the shared vocabulary. First, we removed labels with no counterpart in the vocabulary, or whose definition was inconsistent with the rest of the corpus, such as lick spouts and other experiment-specific keypoints. Second, we adjusted existing labels to make them more consistent across datasets; for example, the Kondo ear labels were adjusted to match the ear landmark definitions of Cheese-2D, which served as the basis for all ear labeling in the corpus. Third, we added keypoints that a dataset did not originally label, in particular where zero-shot predictions of earlier versions of the model performed poorly, such as the fingertips in IBL. These new keypoints were either annotated from scratch, or initialized as pseudo-labels from earlier versions of the model and then corrected and validated by hand.

Most datasets went through several such rounds of revision. The changelog for each dataset (CHANGELOG.md in https://github.com/paninski-lab/mighty-mouse/tree/main/scripts/preprocess, one directory per dataset) records what was changed and how it was done, and is the most up-to-date account of how each dataset was handled.

#### A.3 Corpus construction

##### Visibility

Each keypoint in each frame of each dataset is assigned one of three states. A *labeled* keypoint has an annotated coordinate and is supervised with a Gaussian heatmap target. An *occluded* keypoint belongs to the dataset but is absent or hidden in that frame; it has no coordinate and is supervised with a uniform heatmap target, which teaches the model to predict low confidence everywhere for it. An *unlabeled* keypoint is one the dataset does not annotate, or one that is visible but was never given a coordinate (for example, the left paw in a dataset that labels only the right paw); it contributes no loss, so the model is not taught to expect low confidence for a keypoint that is actually present. For several datasets we added keypoints that are occluded in every frame, such as the ear keypoints in Facemap, where the ears are never visible. Earlier versions of the model sometimes made confident mistakes on these keypoints, for example placing the ears somewhere on the face, and adding the all-occluded columns reduced them.

##### Configuration files

Conversion of each dataset to the shared vocabulary is specified by a configuration file in https://github.com/paninski-lab/mighty-mouse/tree/main/configs/datasets. Each file maps the dataset’s keypoint names to the vocabulary, assigns the side (left or right) of each session, and lists the keypoints and sessions excluded from the corpus.

##### Versioning and reproducibility

Whenever we modify a dataset’s labels, we record the change in that dataset’s changelog and increment its version. The most recent version of each dataset is listed in corpus.md. Each version of the corpus is a set of dataset-specific versions, and the history of these sets is recorded in corpus_history.md. The results described in the paper are from corpus version 14.

#### A.4 Camera viewpoint estimation

The 14 datasets contribute 27 camera views: one per camera of each dataset, with Cheese-2D and Cheese-3D— recorded with slightly different six-camera arrays on different rigs—counted once. Labs often film head-fixed mice from similar positions, so the number of cameras overstates the variety of viewpoints in the corpus. We therefore estimated each camera’s viewing direction relative to the animal from the annotations alone, without camera calibration, and counted how many distinct viewpoints the 27 views represent (Extended Data Fig. 2).

##### Head model

Because the head is fixed, its rigid keypoints keep a constant 3D arrangement and can serve as a calibration object. We used 29 such keypoints: the four contour points and the pupil center of each eye, the nose tip, top and bottom, both upper-lip corners, the mouth, the lower lip, the top and side of each whisker pad and the four points of each ear. Wrists, digit tips and the tongue were excluded because they move relative to the head. We placed these keypoints in a head-centered frame using approximate mouse anatomy, in millimeters, with *x* pointing toward the nose, *y* toward the animal’s left, *z* up and the origin between the eyes. Each camera was modeled as orthographic: a keypoint at **X** projects to image position **u** = *s* Π**RX** + **t**, where **R** is a rotation, Π keeps its first two rows, *s* is a scale in pixels per millimeter and **t** is an image offset. The viewing direction, from the head toward the camera, is the third row of **R**. We report it as an azimuth (0*^◦^* in front of the nose, +90*^◦^* on the animal’s left, −90*^◦^* on its right) and an elevation (positive above the head).

##### Fitting

We fit one camera per recording session. For each keypoint we took its median image position over the session’s labeled frames and kept keypoints labeled in at least 30% of them; sessions with fewer than four keypoints were skipped. Each fit minimized the reprojection error, divided by the spread of the session’s keypoints so that image size does not matter, under a robust (soft-*ℓ*_1_) loss. It was started from 13 rotations, a closed-form affine estimate and 12 orientations spread evenly over the rotation group, and the best solution was kept. Because the anatomical model is only approximate, we refined it jointly with all session cameras while penalizing deviation from the anatomical positions, then refit every session independently against the refined model. IBL right-camera frames, which are mirrored in the corpus to match the left view, were mirrored back, with left and right keypoints swapped, so that the estimate refers to the physical camera.

##### Datasets with few head keypoints

Five datasets label too few head keypoints to determine the rotation: Hantman-MV and Tyssowski label at most one eye and the nose, Cavelli one pupil and two nose points per camera, and Kaufman-water and Murphy-1 only digit tips. For these five, keypoints that the dataset never labels were filled with predictions of a base model trained on all fourteen datasets, made on the dataset’s test frames and kept when their confidence exceeded 0.9; keypoints that the dataset labels always came from the annotations. Only these filled sessions were used for the five datasets, which are marked by open circles in Extended Data Fig. 2b. The other nine datasets used annotations only.

**Extended Data Fig. 2:**
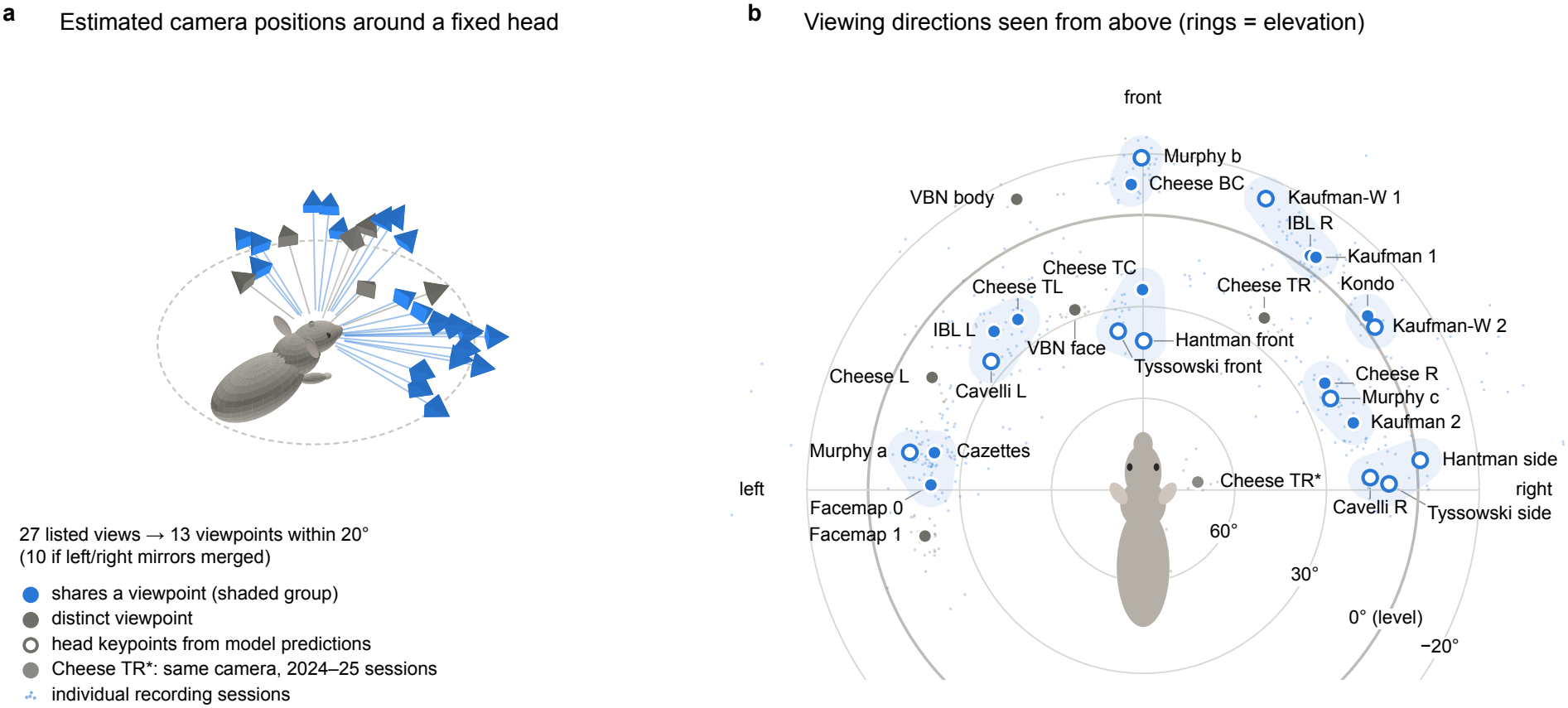
Estimated camera viewpoints. **a,** Each camera view (pyramid) placed along its estimated viewing direction around a head-fixed mouse. Distance from the head scales with the camera’s field of view, not its physical distance. **b,** The same directions seen from above: angle, azimuth around the animal; radius, elevation. Large markers, camera views; small dots, single sessions; open markers, views fitted with model-predicted head keypoints. Shaded regions group views within 20*^◦^* of each other; gray markers have no view within 20*^◦^*. Cheese cameras: T, top; B, bottom; L, left; C, center; R, right. Cheese TR*, the top-right camera in the 2024–25 sessions, not counted as a separate view. Method in Appendix A.4.

##### One direction per view

Sessions of the same view scatter, through small differences in camera placement between sessions and through fitting noise (small dots in Extended Data Fig. 2b). We summarized each view by its densest group of sessions: the session with the most other sessions within 20*^◦^*, averaged with those neighbors. Where this group held no more than half of the view’s sessions, as for the IBL right camera and the Tyssowski side camera, all sessions were averaged instead. Cheese-2D and Cheese-3D sessions were pooled per camera. The Cheese top-right camera sits 56*^◦^* away, and much higher, in the 2024–25 sessions than in the 2023 sessions (10 and 12 sessions). We count it once, at its 2023 position, and show the later position separately (Cheese TR* in Extended Data Fig. 2b). In total, 462 sessions entered the estimates.

##### Counting viewpoints

We grouped the 27 views by complete-linkage clustering of the angles between their viewing directions, so that every two views in a group are less than a threshold apart. At 20*^◦^* the 27 views form 13 groups, and the count changes little with the threshold: 16 groups at 15*^◦^* and 9 at 30*^◦^*. Eight groups combine views from different datasets (Extended Data Fig. 2b, blue shading); Facemap camera 2, Cheese left, Cheese top right and both AIND-VBN views have no other view within 20*^◦^*. Training applies horizontal flips with left and right labels swapped (Appendix B.3), so a camera on the animal’s right yields images resembling mirrored images from a camera on its left. Treating each view and its mirror image as the same, by reflecting every direction to the animal’s left before clustering, leaves 10 groups at 20*^◦^*. All views lie within 102*^◦^* of the front of the animal and between 20*^◦^* below and 41*^◦^* above the head, apart from the later Cheese top-right position at 71*^◦^*; no camera films the animal from behind.

##### Accuracy

These directions are estimates from an approximate head model, not calibrations. Cheese-2D and Cheese-3D are separate datasets, with their own sessions and labels, recorded on the same six cameras, and their separate estimates agree to within 2–15*^◦^* (median 8*^◦^*), which indicates the size of the error. Views in which only one side of the face is labeled are less certain: their keypoints lie close to a plane, and an orthographic fit cannot fully distinguish a face turned toward the camera from one turned away. Sessions of such views can split between two solutions, most clearly for AIND-VBN body, whose sessions fall near 25*^◦^* and near 110*^◦^* azimuth. The orthographic model also gives no camera distance; in Extended Data Fig. 2a each camera is placed 26 + 0.75 *w* mm from the head, where *w* is the width of its image at the head in millimeters, so distance indicates only the field of view.

### B Mighty Mouse

#### B.1 Head architecture and sampling temperature

Two design choices decide how a single model absorbs datasets that differ in size and in vocabulary: how often samples from each dataset are drawn during training, and whether they share output channels.

##### Heatmap head

Following the Lightning Pose implementation (Biderman et al., 2024a), the spatial backbone features are upsampled using pixel shuffle followed by a transposed convolution. Unlike the stock linear head, the head used here is nonlinear: the transposed convolution outputs 256 channels, followed by layer normalization over channels, a ReLU and a 1×1 convolution to one channel per keypoint. A spatial softmax then normalizes each keypoint heatmap, so the model predicts heatmaps rather than regressing keypoint coordinates directly. The 42-channel ViT-B head has approximately 0.45M trainable parameters.

##### Sampling temperature

Datasets are drawn with temperature-scaled sampling, as in multilingual training (Arivazhagan et al., 2019; Conneau et al., 2020). The supervised heatmap loss weights every annotated keypoint equally, so a dataset’s influence on the gradient is its share of annotated keypoint *observations*, not of frames. Writing *n_d_* for the training frames of dataset *d* and *k̅_d_* for its mean number of annotated keypoints per frame, its supervision mass is

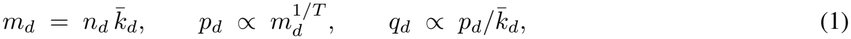

where *p_d_* is the share of supervision the sampler targets; *q_d_* the probability with which it draws a frame from *d*; and *T >* 0 is the dataset-sampling temperature. The division by *k̅_d_* converts a supervision target into a frame target, and it matters here because *k̅_d_* ranges from 4.0 on Kaufman-water to 20.1 on Cheese-2D: a Cheese-2D frame contributes more than five times as many supervised keypoints as a Kaufman-water frame on average. *T* =1 gives *q_d_ ∝ n_d_*, frame-proportional sampling, identical in expectation to a plain shuffled loader; *T → ∞* equalizes supervision across datasets regardless of size. Table 3 gives both shares at each temperature.

An epoch under this sampler ends when any dataset’s queue is first exhausted, so epoch length depends on the temperature and varies slightly between epochs. Every schedule in this work is therefore defined in optimizer steps rather than epochs, including validation.

##### Shared and per-dataset heads

A *shared* head uses the same 42 output channels for every dataset. Annotations of the same keypoint update the same output channel across sources; channels absent from a dataset’s labels remain available at inference. A *per-dataset* design instead learns a separate head for each source. To predict an unseen target’s keypoints, those heads must be selected or combined.

For the per-dataset design we compare inference with an oracle supplying source-dataset identity against inference without that identity. In the latter case, supporting heads vote for each keypoint, weighted by confidence raised to a power *γ*. Heads below a confidence floor are excluded; if none passes, the most confident supporting head is used. This additional combination rule is unnecessary for the shared head.

Extended Data Fig. 3 compares the head designs at *T* ∈ {1, 2, ∞}, with source-dataset identity supplied to the per-dataset heads. Equal supervision across datasets (*T → ∞*) gives the highest error for both designs, while *T* = 2 performs slightly better than *T* = 1 for the shared head. These single-seed comparisons do not establish a reliable accuracy advantage for either head design. We therefore use a shared head at *T* = 2: it provides one prediction per keypoint without requiring source-dataset identity or a rule for combining heads, while partially balancing supervision across datasets.

#### B.2 Data augmentation

The 14 datasets differ in how much of the frame the animal occupies. We measure apparent scale as keypoint distances in percent of frame width (Table 4). The distance most datasets share is the eye-to-nose_tip distance, labeled by ten of the fourteen: it ranges from 19.4% on Kaufman and 23.2% on IBL to 62.4% on Facemap, a factor of 3.2 between the extremes, with Facemap by far the most magnified. The four datasets without that pair are compared through eye width (AIND-VBN face) or the spread of the digit tips (Tyssowski, Kaufman-water and Murphy-1), which places all four close to IBL’s scale.

**Table 3:** Dataset sampling at each temperature. *n_d_* is the number of training frames and *k̅_d_* the mean number of annotated keypoints per frame, so the supervision mass *m_d_* = *n_d_k̅_d_* is the count of labeled keypoint observations a dataset contributes. The sampler targets a supervision share *p_d_ ∝ m_d_*^1*/T*^ and converts it to the frame-draw probability *q_d_ ∝ p_d_/k̅_d_*. *T* =1 is frame-proportional and equivalent to a plain shuffled loader; *T* =*∞* equalizes supervision exactly. Note that the two columns differ: Cheese-2D annotates 20.1 keypoints per frame against Kaufman-water’s 4.0, so it needs far fewer frames to reach the same supervision.

|  |  |  |  | frames drawn *q<sub>d</sub>* |  |  | supervision received |  |  |
| Dataset | *n<sub>d</sub>* | *k̄<sub>d</sub>* | *m<sub>d</sub>* | *T*=1 | *T*=2 | *T*=∞ | *T*=1 | *T*=2 | *T*=∞ |
|---|---|---|---|---|---|---|---|---|---|
| Facemap | 2,400 | 7.5 | 17,901 | 11.2% | 11.2% | 8.3% | 8.2% | 8.7% | 7.1% |
| IBL | 5,962 | 10.5 | 62,432 | 27.9% | 15.0% | 5.9% | 28.5% | 16.3% | 7.1% |
| Cheese-2D | 665 | 20.1 | 13,395 | 3.1% | 3.6% | 3.1% | 6.1% | 7.5% | 7.1% |
| Cazettes | 830 | 9.0 | 7,475 | 3.9% | 6.0% | 6.9% | 3.4% | 5.6% | 7.1% |
| Kondo | 439 | 11.2 | 4,921 | 2.1% | 3.9% | 5.5% | 2.3% | 4.6% | 7.1% |
| Hantman-MV | 192 | 12.4 | 2,378 | 0.9% | 2.5% | 5.0% | 1.1% | 3.2% | 7.1% |
| Cheese-3D | 1,692 | 18.9 | 31,948 | 7.9% | 5.9% | 3.3% | 14.6% | 11.6% | 7.1% |
| Kaufman | 1,808 | 15.9 | 28,800 | 8.5% | 6.7% | 3.9% | 13.2% | 11.1% | 7.1% |
| AIND-VBN body | 489 | 14.3 | 6,973 | 2.3% | 3.7% | 4.3% | 3.2% | 5.4% | 7.1% |
| AIND-VBN face | 490 | 14.0 | 6,878 | 2.3% | 3.7% | 4.4% | 3.1% | 5.4% | 7.1% |
| Cavelli | 218 | 4.6 | 999 | 1.0% | 4.3% | 13.5% | 0.5% | 2.1% | 7.1% |
| Tyssowski | 174 | 5.4 | 932 | 0.8% | 3.6% | 11.5% | 0.4% | 2.0% | 7.1% |
| Kaufman-water | 2,506 | 4.0 | 10,024 | 11.7% | 15.7% | 15.4% | 4.6% | 6.5% | 7.1% |
| Murphy-1 | 3,480 | 6.8 | 23,640 | 16.3% | 14.2% | 9.1% | 10.8% | 10.0% | 7.1% |

**Extended Data Fig. 3:**
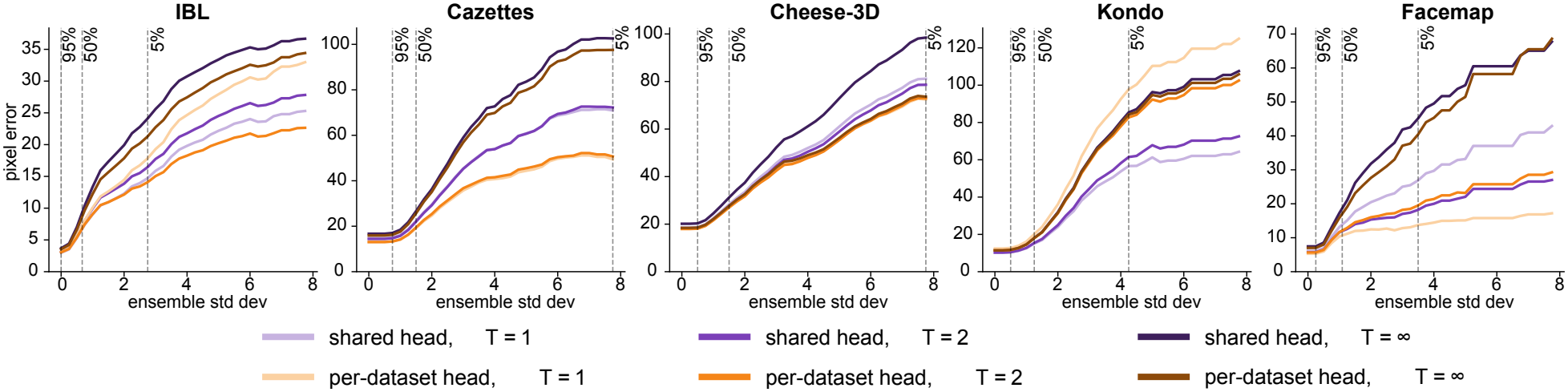
Head architecture and dataset sampling temperature. Pixel error against ensemble standard deviation (Appendix B.4) on each dataset’s held-out frames, for a single shared 42-keypoint head and for one head per source dataset, each trained at sampling temperature *T* ∈ {1, 2, ∞} (Table 3). All six models are trained on five datasets (IBL, Cazettes, Cheese-3D, Kondo, Facemap), so this fixes the recipe rather than testing transfer, and the per-dataset heads are shown with an oracle supplying the dataset identity, the condition most favorable to them. Performance varies with dataset and temperature; this panel shows the comparison with source-dataset identity supplied. The shared head at *T* =2 gives a single prediction for every keypoint without dataset-specific head selection.

SuperAnimal (Ye et al., 2024) handles multiple scales at inference, searching over a pyramid of input scales, which multiplies the cost of every prediction a lab ever makes. We handle it during training: each dataset is augmented over its own zoom range, chosen so that it is seen approximately at both the smallest and the largest apparent scale in the corpus, and inference is unchanged. Datasets recorded near IBL’s scale (Hantman-MV, Kaufman, Kaufman-water, both AIND-VBN views, Cavelli, Tyssowski and Murphy-1) reuse IBL’s range, and Cheese-3D, recorded on the same rig and cameras as Cheese-2D, reuses Cheese-2D’s. The ranges are therefore asymmetric and dataset-specific: Facemap must be shrunk to reach IBL’s scale, and IBL enlarged to reach Facemap’s. Table 4 gives every range with the apparent-scale factor it reaches at each end, and Extended Data Fig. 4a illustrates the smallest and largest apparent scales produced by these zoom ranges.

**Table 4:** Dataset-specific zoom ranges and distances between keypoints. During training, imgaug’s CropAndPad was applied to each frame with probability 0.4. For each size a fraction *p* was drawn independently from the dataset’s range to determine how much to crop (*p <* 0) or padded (*p >* 0) before resizing to the original frame dimensions. *Enlarged* and *shrunk* give the fold increase and fold decrease in apparent mouse size when all four sides use the same endpoint of the range. Distances between keypoints are medians across labeled frames, expressed as a percentage of frame width. Eye–nose spans the eye center to the nose tip, eye width spans the back to the front of the eye, and digit spread spans the tips of digits 1 and 4 on one paw. A dash indicates that the dataset lacks annotations for that keypoint pair.

|  |  | apparent size at the ends |  | apparent scale (% of frame width) |  |  |
| Dataset | *p* range | enlarged | shrunk | eye–nose | eye width | digit spread |
|---|---|---|---|---|---|---|
| Facemap | [−0.15, 2.0] | 1.4× | 5.0× | 62.4 | 18.0 | – |
| IBL | [−0.4, 0.15] | 5.0× | 1.3× | 23.2 | – | 6.6 |
| Cheese-2D | [−0.25, 1.0] | 2.0× | 3.0× | 28.0 | 7.7 | 8.6 |
| Cazettes | [−0.375, 0.25] | 4.0× | 1.5× | 39.1 | – | 10.7 |
| Kondo | [−0.33, 0.5] | 2.9× | 2.0× | 30.9 | 6.3 | – |
| Hantman-MV | [−0.4, 0.15] | 5.0× | 1.3× | 26.2 | 6.8 | 8.8 |
| Cheese-3D | [−0.25, 1.0] | 2.0× | 3.0× | 29.0 | 7.7 | – |
| Kaufman | [−0.4, 0.15] | 5.0× | 1.3× | 19.4 | 4.0 | 5.8 |
| AIND-VBN body | [−0.4, 0.15] | 5.0× | 1.3× | 25.5 | 6.0 | – |
| AIND-VBN face | [−0.4, 0.15] | 5.0× | 1.3× | – | 6.6 | – |
| Cavelli | [−0.4, 0.15] | 5.0× | 1.3× | 24.5 | – | – |
| Tyssowski | [−0.4, 0.15] | 5.0× | 1.3× | – | – | 6.5 |
| Kaufman-water | [−0.4, 0.15] | 5.0× | 1.3× | – | – | 7.7 |
| Murphy-1 | [−0.4, 0.15] | 5.0× | 1.3× | – | – | 7.2 |

Extended Data Fig. 4b compares dataset-agnostic augmentation (“DLC-style”) with zoom-in/out on leave-one-out models, so every model is scored zero-shot on a rig it never saw. The benefit tracks the gap each rig has to close: Facemap, with the largest gap, improves the most, Cheese-3D and Kondo follow, and IBL, which sets the corpus reference scale and has no gap, is slightly worse.

#### B.3 Training details

All models are heatmap estimators with a DINOv3 ViT-B backbone and mean-squared-error heatmap loss, trained at 384 × 384 pixel resolution. We use DINOv3 as a strong generic initialization: its self-supervised patch representations retain the spatial information needed for keypoint localization without pose-specific pretraining (Siméoni et al., 2025). At 384 × 384 the ViT-B base model trains in about 3.5 hours on a single NVIDIA A100 GPU, which keeps the leave-one-out and few-shot experiments practical. We use the same backbone architecture throughout this study, but the shared vocabulary and adaptation objective are not tied to DINOv3, allowing future visual foundation models to be incorporated as they improve.

Base models are trained for 14,000 steps with batch size 32 and Adam optimizer at learning rate 5 × 10^−5^. The backbone is frozen for the first 3,000 steps; after that its learning rate is raised linearly from 0.1 to 1 times the head learning rate over 1,000 steps, and gradient norms are clipped at 1.0. The learning rate for both backbone and head is reduced by a factor of 0.5 at steps 6,000, 8,000 and 10,000. The training frames are split 95%/5% into training and validation sets. We use sampling temperature *T* = 2, the intermediate setting between frame-proportional sampling and equal supervision across datasets (Appendix B.1). Because an epoch ends when the first dataset’s queue

**Extended Data Fig. 4:**
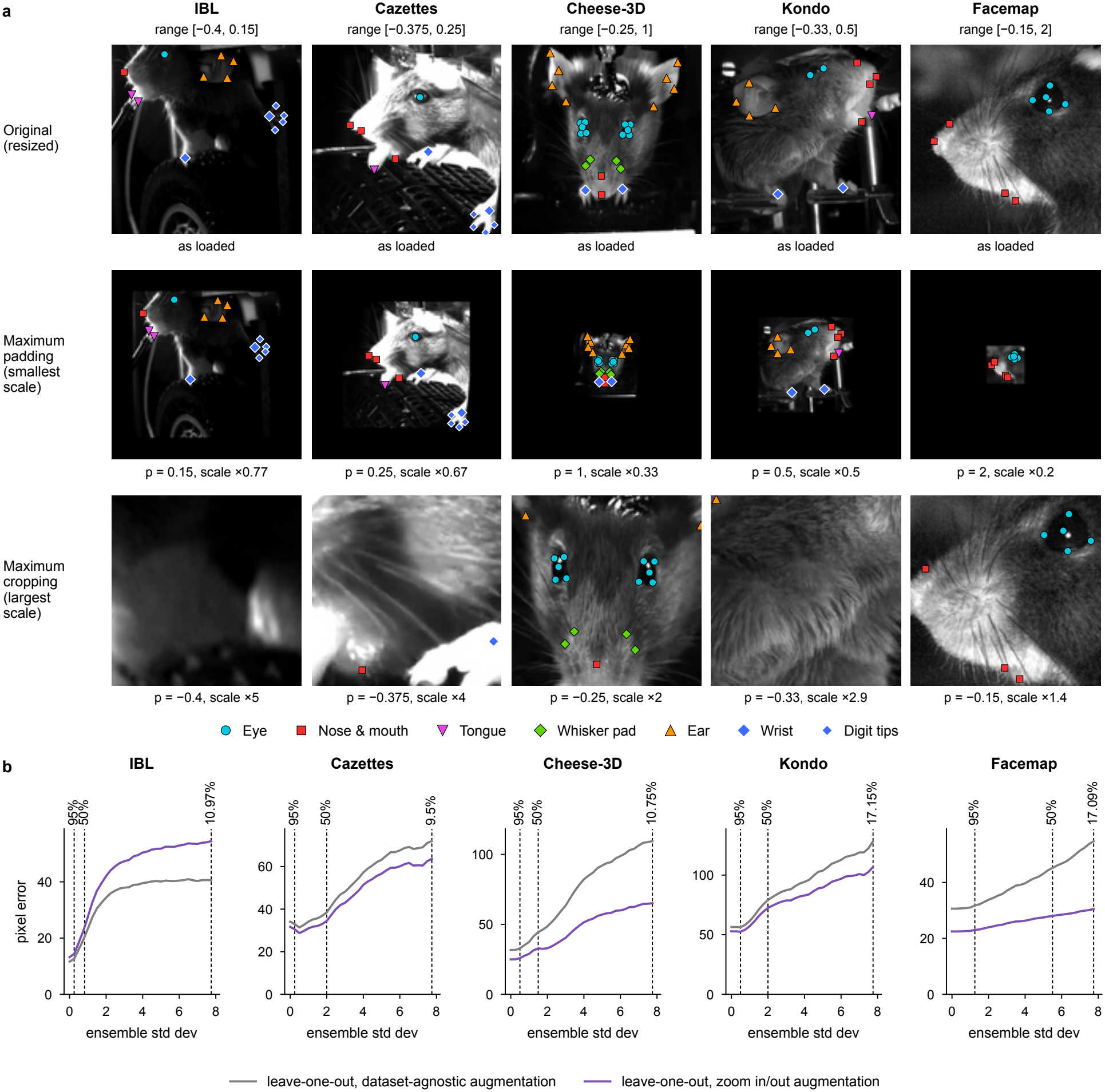
Dataset-specific zoom augmentation and zero-shot keypoint prediction across augmentation strategies. **a,** illustrates one of the five zoom ranges used during training (Table 4). From top to bottom, rows show the original frame (resized to 384 × 384), maximum padding (smallest apparent mouse size) and maximum cropping (largest apparent mouse size). Dots mark annotated keypoints. To illustrate each extreme, the same crop or padding fraction *p* is applied to all four sides. During training, *p* was sampled independently for each side. **b,** Supported-keypoint pixel error on each dataset’s held-out frames, from a *leave-one-out* model that never saw that dataset, trained with dataset-agnostic augmentation or with the per-dataset zoom-in/out augmentation. Axes as defined in Appendix B.4. is exhausted, its length varies under temperature sampling, so validation runs every 250 steps rather than every epoch, and the checkpoint with the best validation performance is kept. During training, horizontal flips are also applied, with labels swapped between left and right keypoint partners. We use one model seed throughout; the leave-one-out models differ only in the dataset withheld.

#### B.4 Evaluation

Pixel error is the Euclidean distance at native resolution on held-out test frames, over keypoints annotated as visible; test sessions are disjoint from training sessions. Few-shot results use three annotation subsets and a single model seed. Figures that plot error against ensemble standard deviation follow Biderman et al. (2024a): the standard deviation of each (frame, keypoint) prediction is computed across all models in the panel, and each curve gives the mean error over points whose standard deviation exceeds a threshold (dashed lines: thresholds keeping 95, 50 and 5% of points). The 50th-percentile operating point is the mean error over the harder half of the points.

##### Zero-shot evaluation

To simulate a lab applying Mighty Mouse to data it has never seen, we trained a leave-one-out (LOO) model for each target dataset, withholding that dataset from training (for Cheese-2D and Cheese-3D, which share a rig and mice, both were withheld together), and applied it without any adaptation. We scored each LOO model on the target’s held-out test frames, using the median pixel error over annotated frame–keypoint pairs without a confidence threshold, restricted to supported keypoints: those the target annotates and the LOO model learned from other datasets. Keypoints annotated only by the target cannot be predicted by its LOO model and are excluded. Transfer keypoints, which the target does not annotate, have no ground truth, so we assessed them qualitatively by overlaying the LOO model’s predictions on example frames from every camera view, showing only predictions above a confidence threshold 0.7 (Extended Data Fig. 5). To test whether confidence is informative without labels, we binned zero-shot predictions by confidence and computed the median error in each bin on visible labels, and compared the distribution of confidence on visible labels with that on entries the annotators marked occluded (Extended Data Fig. 6). Each LOO model uses a single model seed.

**Extended Data Fig. 5:**
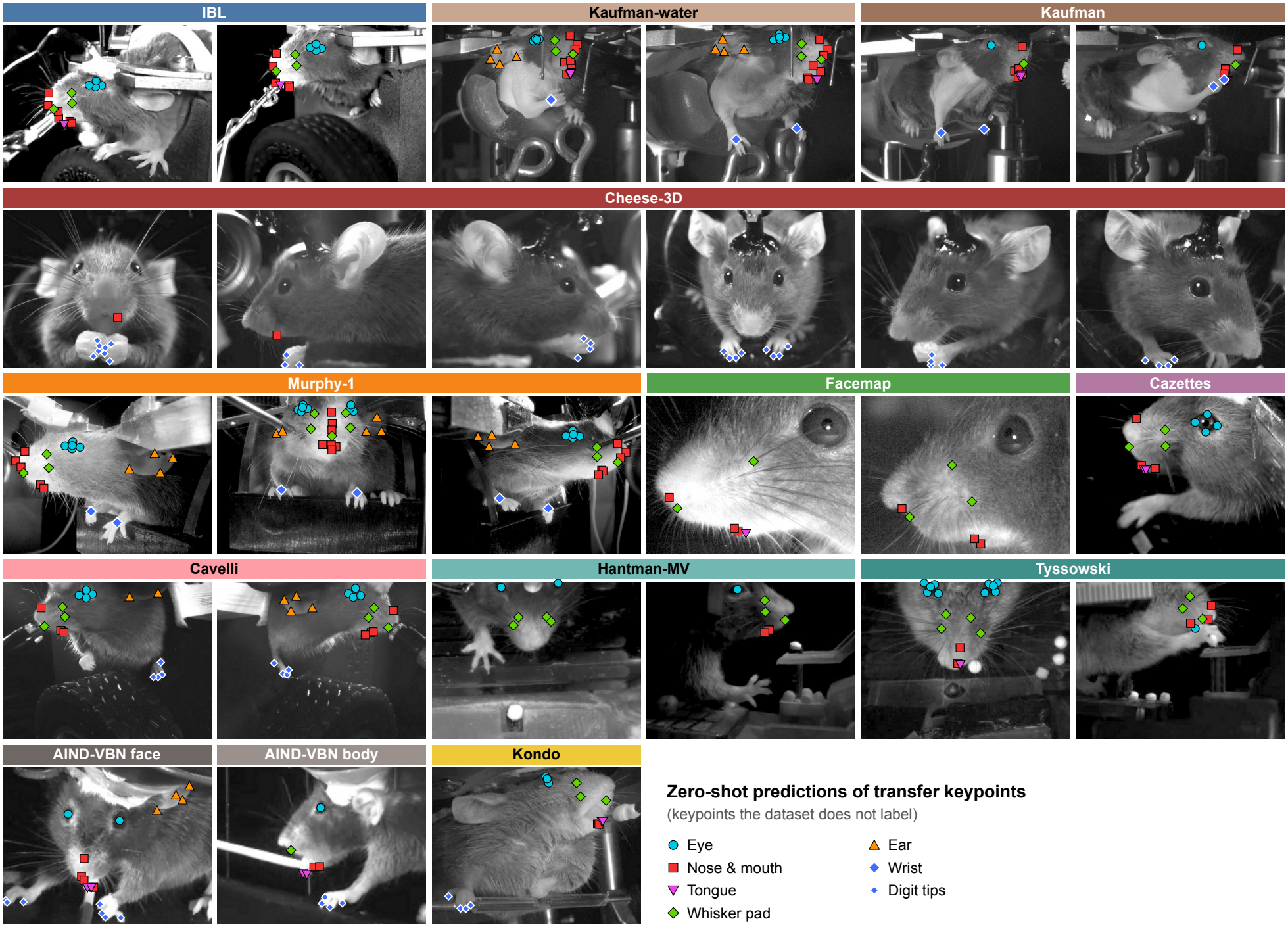
Zero-shot transfer keypoints. Predictions of each dataset’s leave-one-out model, which never saw that dataset, on one frame per camera view, shown only for the keypoints the dataset does not label: every marker is a keypoint the lab would inherit from the other datasets. Low-confidence predictions are not shown. Markers as in Fig. 1a. Images are cropped and brightened for visibility.

**Extended Data Fig. 6:**
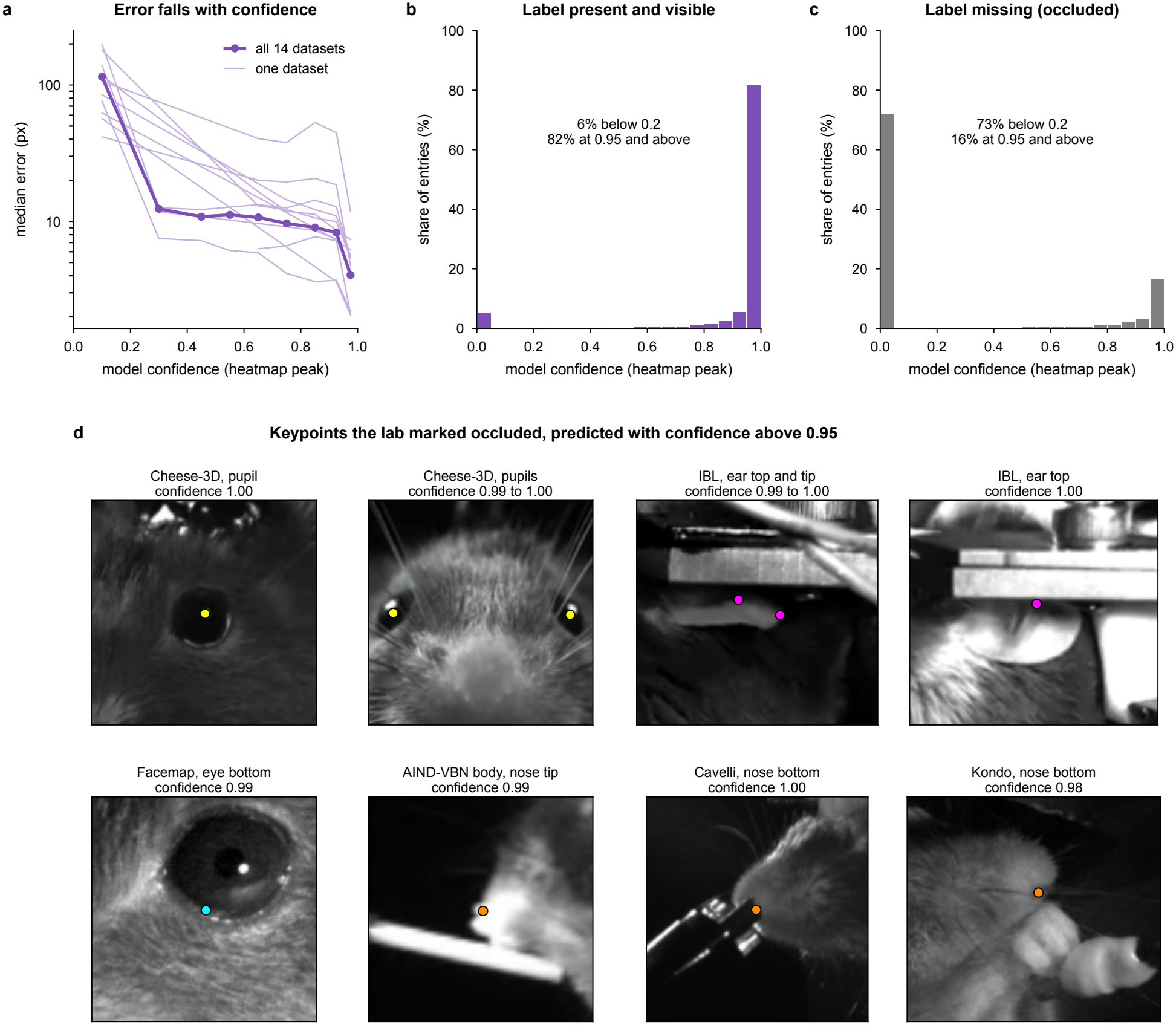
Confidence of zero-shot predictions. We evaluated each leave-one-out model on held-out test frames for keypoints annotated in the target dataset and learned from other datasets. **a,** Median pixel error per confidence bin (heatmap peak) over the 53,449 visible test labels; thick line: all 14 datasets pooled; thin lines: individual datasets (bins with at least 20 labels). **b,** Distribution of the model’s confidence where the label is present and visible. **c,** The same where the dataset’s label for that keypoint is missing in the frame (13,326 entries, annotated as occluded): most receive low confidence, but 16% receive 0.95 or more. **d,** Examples of such entries from six datasets: keypoints the lab marked occluded, which the model places on the partly hidden or poorly visible structure (pupils, the edge of an ear under the head plate, the bottom of the eye, the nose tip and bottom). Such points are hard to annotate consistently, and the model’s confident estimate is plausible. Hidden or out-of-view paws (wrists, digit tips) are the exception: the model can place them confidently at the image border or onto the other paw.

### C Scaling data and model size

#### Scaling data

To test whether pooling more datasets helps a lab the model has never seen, we train ViT-B base models on 3, 6 and 9 randomly drawn datasets of the final corpus (three nested draws per size: the 3-dataset subset lies inside the 6-dataset one, which lies inside the 9-dataset one; no draw contains the target or its same-rig or same-lab partner) and compare them with the leave-one-out models used throughout the paper, on the five datasets recorded with synchronized cameras (Extended Data Fig. 7a,b). Besides the zero-shot pixel error, we measure how consistent the predictions are across views: for each keypoint we stack its 2-D positions in all views and score the distance from the 3-D subspace that the human labels span (multi-view PCA Mahalanobis distance; a value near that of the labels means the views agree as well as the annotations do). The leave-one-out model has the lowest multi-view distance on all five datasets and the lowest pixel error on four (on Cheese-3D it ties the 9-dataset models).

#### Scaling backbone size

We compare DINOv3 ViT-S (21M parameters), ViT-B (86M) and ViT-L (300M) backbones at 384 × 384, each scored zero-shot by the leave-one-out model on seven targets (Extended Data Fig. 7c). ViT-B improves on ViT-S across all datasets available for analysis (−16%, seven of seven). ViT-L improves on ViT-B on five of seven (−3% on average), with the largest gain on Kaufman-water (−16%); it is worse on Tyssowski (+12%) and Hantman-MV (+2%). We therefore use ViT-B throughout; whether ViT-L’s smaller and less consistent gain justifies its cost remains to be settled as the corpus continues to grow.

**Extended Data Fig. 7:**
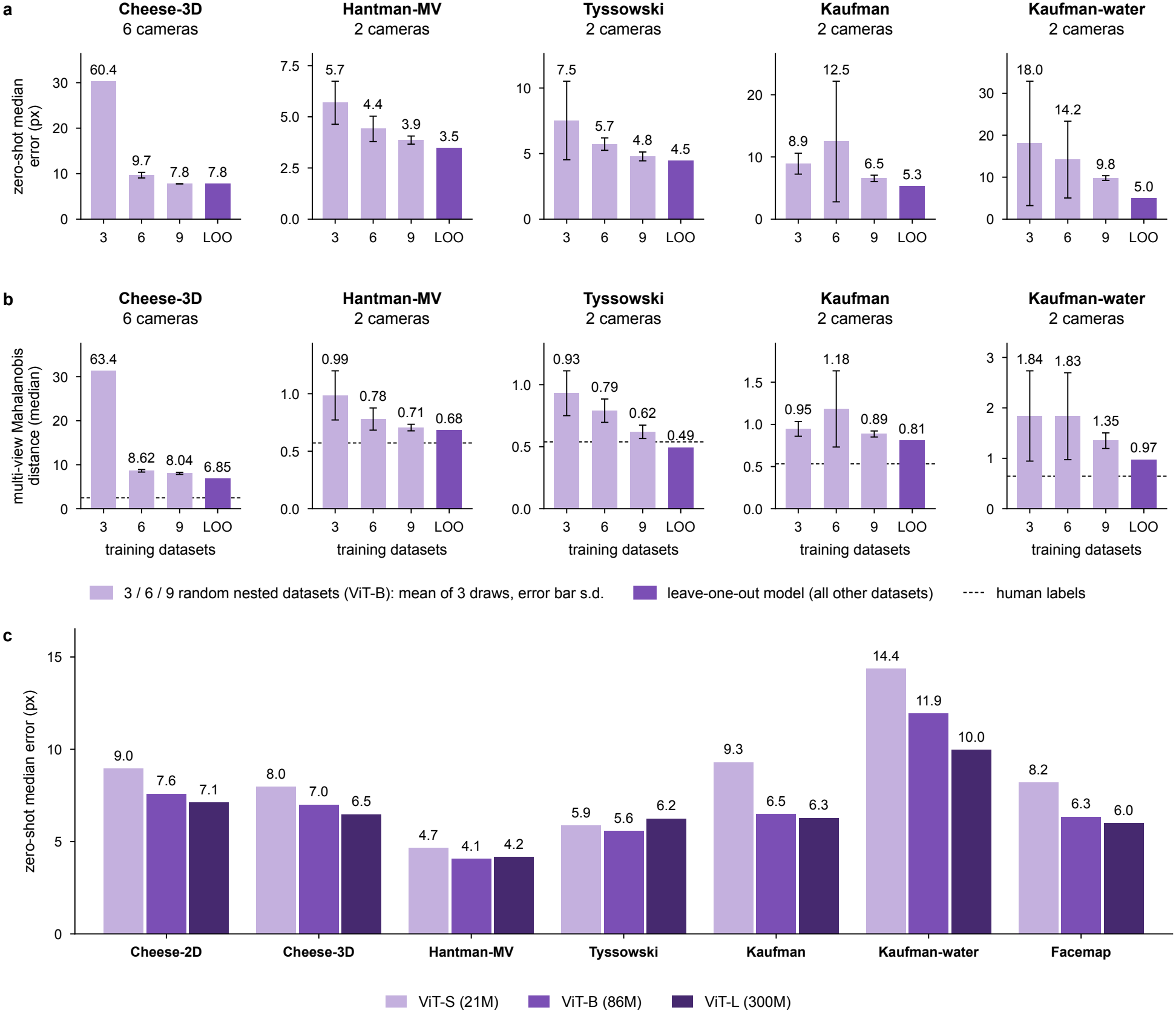
Scaling training data and backbone size improves Mighty Mouse’s zero-shot accuracy. **a,** Zero-shot median pixel error on five multi-view datasets for ViT-B base models trained on 3, 6 or 9 randomly drawn datasets (light purple; bars are the mean over three nested draws, error bars the standard deviation) and for the leave-one-out model (purple). Every labeled keypoint in every view, training and test frames pooled. **b,** Cross-view consistency for the same models, measured by the median Mahalanobis distance from the 3D subspace fitted to human annotations. Only keypoints labeled in every view were included. Dashed lines show the corresponding distance for human labels. The truncated Cheese-3D bars in a,b are labeled with their means **c,** Median zero-shot pixel error on seven held-out datasets as DINOv3 backbone size increases from ViT-S (21 million parameters) to ViT-B (86 million) and ViT-L (300 million). All panels pool training and test frames from each held-out dataset, with one seed per model.

### D Baselines

#### D.1 Facemap

We compare Mighty Mouse with the released Facemap pose model (version 1.0.8, base model) (Syeda et al., 2024), the existing pretrained model for head-fixed mice. It predicts a fixed set of facial keypoints, of which eight are in our vocabulary: the four eye corners, the nose tip and top, the mouth and the lower lip. We score these on each dataset’s test frames as the median pixel error over all annotated frame–keypoint pairs, without a confidence threshold (Extended Data Fig. 8).

On Facemap’s own held-out test set (100 frames from four sessions) both models have seen this lab: the Facemap model was trained on its data, and Mighty Mouse on all fourteen datasets, including Facemap’s training frames. The two are equally accurate (median 3.2 versus 3.4 pixels for Mighty Mouse and the Facemap model; Extended Data Fig. 8a).

The Facemap model is trained on close-up side views of the face and is not meant to be applied to whole frames. On the full, uncropped side-view test frames of the other datasets, where the face fills only part of the image, its median error is 157 pixels (19–267 pixels per dataset). A Facemap user therefore first draws a box around the face. We emulate this in two ways (Extended Data Fig. 8b): a crop for every frame, placed and scaled from that frame’s own eye and nose annotations so that the face sits as in Facemap’s training frames, which is a best case that no user has; and a single crop per recording session, from the session’s median eye and nose position, which a user would draw once since the head is fixed. We score only side-view cameras, because the Facemap model has never seen the face from the front, top or bottom: on those cameras its median error remains 15–67 pixels even with the per-frame crop, so including them would measure the change of viewpoint rather than the model. The comparison uses the six other datasets that annotate at least the eye and the nose tip: Cheese-2D, Cheese-3D, Hantman-MV, Kaufman, AIND-VBN body and Kondo. Mighty Mouse is the leave-one-out model that never saw the target dataset.

With the per-frame crop for the Facemap model and the whole frame for Mighty Mouse, Mighty Mouse is more accurate on 30 of the 36 dataset–keypoint pairs (Extended Data Fig. 8c); with the same session crop given to both models, on 33 of 36 (Extended Data Fig. 8d). Pooled over all 8,038 annotated points, the median error of the Facemap model is 13.4 pixels with the per-frame crop and 13.5 pixels with the session crop, against 4.0 pixels for Mighty Mouse on the whole frame and 3.5 pixels on the session crop. Cropping therefore barely changes the Facemap model, and the gap does not come from how the input is framed. Where the Facemap model is ahead, the difference is at most 2 pixels. It fails on the eye in Kaufman and Kondo, where the eye is small and partly hidden by the head plate. Outside its training labs, part of each model’s error reflects differences in where labs place a keypoint rather than localization alone. We do not evaluate Facemap’s refinement on new labels; few-shot adaptation of Mighty Mouse is in Figure 3d.

#### D.2 SuperAnimal

We compare Mighty Mouse with the released SuperAnimal models (Ye et al., 2024), the pretrained pose models of DeepLabCut, applied zero-shot to each dataset’s held-out test frames. SuperAnimal-Quadruped (trained on Quadruped-80K, 39 keypoints) and SuperAnimal-TopViewMouse (trained on TopViewMouse-5K, 27 keypoints) were run with DeepLabCut 3.0.2 and its default configuration: an HRNet-W32 pose model on the box of a Faster R-CNN (ResNet-50 FPN v2) animal detector. We use DeepLabCut’s own image-inference path for SuperAnimal models, with one animal per frame, frames as stored, and no video adaptation, fine-tuning or test-time augmentation. Since every frame contains exactly one mouse, we take the detector’s highest-scoring box at any confidence; on the 0.1% of frames where the Quadruped detector finds no animal, the whole frame is used as the box (the same rule is applied to TopViewMouse).

Only keypoints with the same anatomical definition are compared (Extended Data Fig. 9a). Four correspond directly: SuperAnimal’s nose, lower jaw, ear base and ear end are our nose tip, lower lip, ear base and ear tip. Two are derived from several of our labels, because SuperAnimal places a single point where we annotate a contour or a hand: its eye is compared with the centroid of our four eye-contour points (for Kondo, which annotates only the two corners, their midpoint), and its front paw with the centroid of the wrist and the four digit tips. Mighty Mouse’s prediction for a derived point is computed in the same way from its own predictions, and a derived point is scored only on frames where all of its inputs are annotated. Left and right refer to the animal’s sides in both vocabularies. Pairs that are plausible but differently defined (SuperAnimal’s eye against our pupil, its front paw against our wrist, its upper jaw against our nose bottom, and its mouth corners against Facemap’s mouth) are not included. The remaining keypoints of our vocabulary (digit tips, eye-contour points, nose top, upper lip, tongue, whisker pad, ear top and bottom) have no SuperAnimal counterpart, so Murphy-1 and Kaufman-water, which annotate only digit tips, are excluded. This leaves 14,056 annotated frame–keypoint pairs on 3,647 test frames from twelve datasets. Both models are scored on exactly these pairs, as the median and mean pixel error without a confidence threshold. Mighty Mouse is the leave-one-out model that never saw the target dataset, applied to the whole frame.

**Extended Data Fig. 8:**
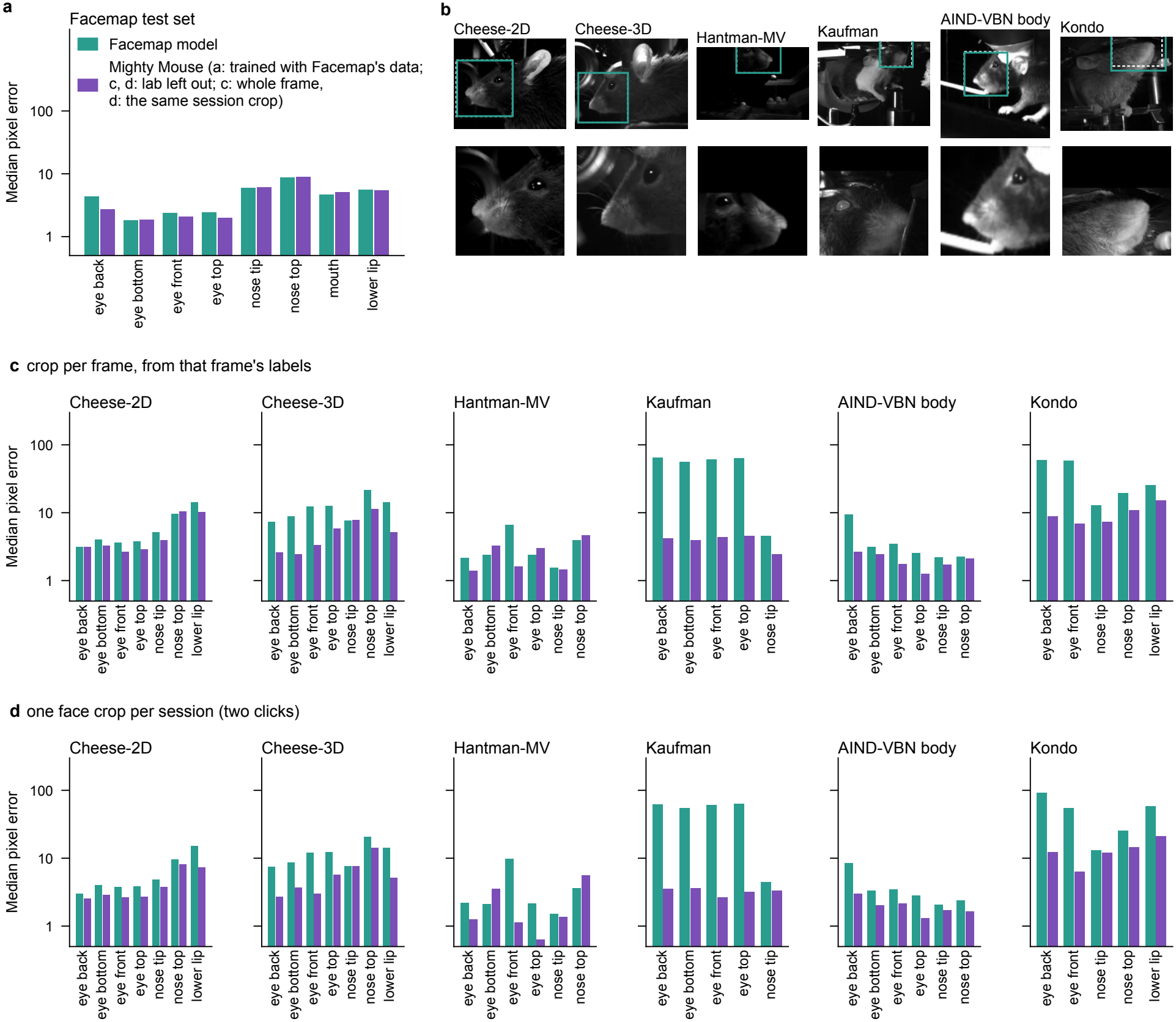
Mighty Mouse outperforms Facemap on external datasets. **a,** Median pixel error per keypoint on Facemap’s held-out test set. Both models saw Facemap training frames. In **a,c,d** error is shown on a log scale for annotated keypoints predicted by both models (Facemap, teal on the plots, and Mighty Mouse, purple). **b,** Example side view from each external dataset. Top, the full frame with a crop based on that frame’s eye and nose annotations (dashed white) and a fixed crop for the session (teal). Bottom, the session crop. **c,** Facemap received the per-frame crop and Mighty Mouse received the full frame. Mighty Mouse was trained with each target dataset held out. **d,** With both models given the same session crop, Mighty Mouse had lower median error for 33 of 36 dataset–keypoint pairs (Appendix D.1).

**Extended Data Fig. 9:**
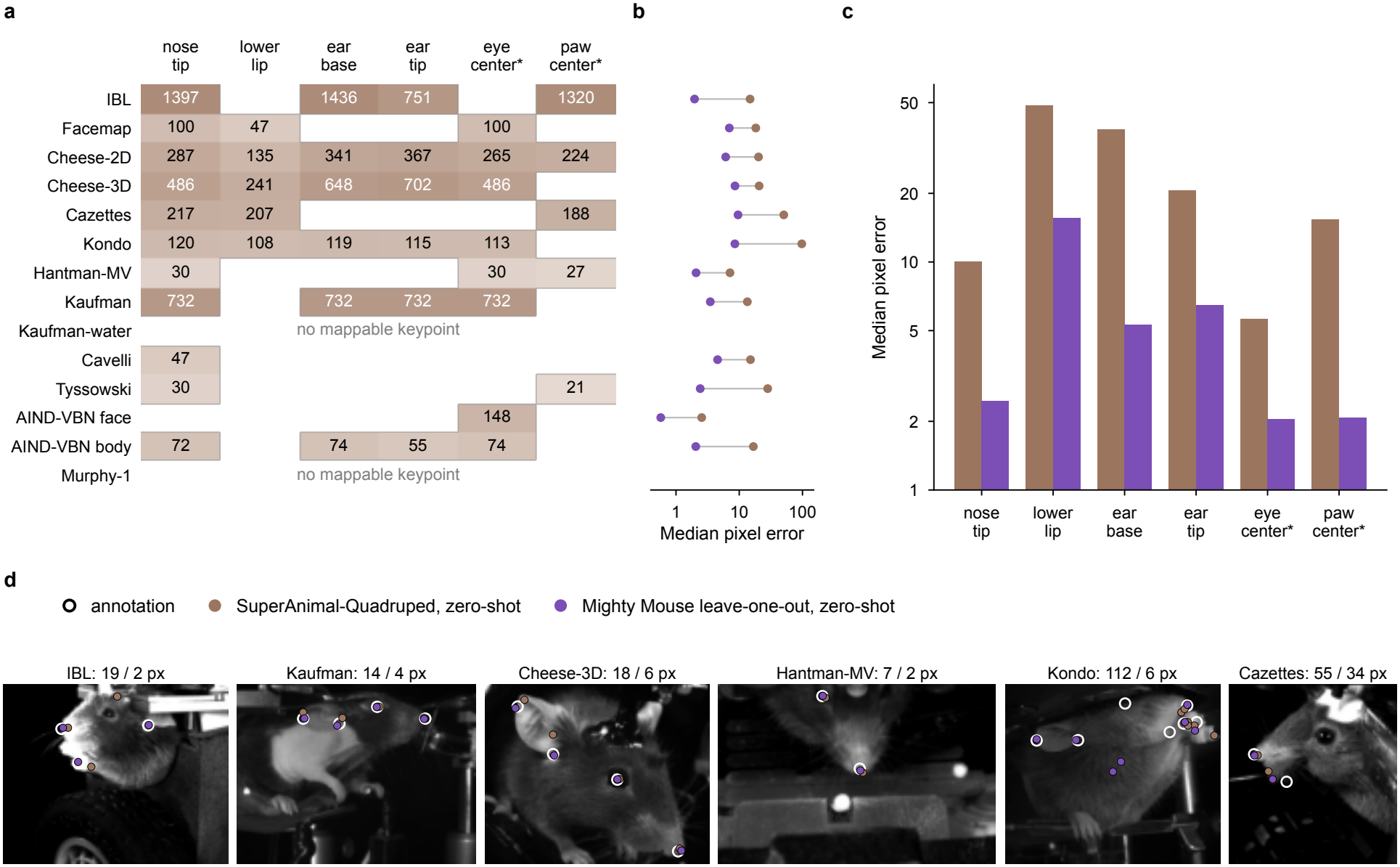
Mighty Mouse outperforms SuperAnimal-Quadruped on all 12 held-out datasets. **a,** Keypoints on which SuperAnimal-Quadruped can be compared with Mighty Mouse, per dataset: number of annotated test frame–keypoint pairs (left and right pooled); empty cells, the dataset does not annotate that keypoint. *^∗^*Derived from several of our labels: eye center, centroid of the four eye-contour points; paw center, centroid of the wrist and four digit tips. **b,** Median zero-shot pixel error per dataset for SuperAnimal-Quadruped (brown) and the leave-one-out Mighty Mouse model (purple), on the pairs counted in (a); rows as in (a). **c,** Median zero-shot pixel error per keypoint, pooled over datasets, for SuperAnimal-Quadruped and the leave-one-out Mighty Mouse model on the same pairs. **d,** Test frames from a subset of datasets, chosen as the frame with that dataset’s median SuperAnimal error: annotations (rings), SuperAnimal-Quadruped (brown) and Mighty Mouse (purple); titles give the median error of SuperAnimal / Mighty Mouse on the frame.

SuperAnimal-TopViewMouse is trained on top-down views, which none of our datasets has. Its detector finds no mouse on 39% of the test frames, and with the whole frame as the box on those frames its pooled median error is 218 pixels, so we report SuperAnimal-Quadruped, whose detector finds the mouse on all but 0.1% of the frames, in every camera view. Its pooled median error is 18.3 pixels against 3.6 pixels for Mighty Mouse (mean 40.5 versus 16.9 pixels), and Mighty Mouse has the lower median on all twelve datasets (Extended Data Fig. 9b) and on every keypoint (Extended Data Fig. 9c, d). Side swaps do not explain the gap: taking the closer of SuperAnimal’s two sides lowers its error on only 12% of the bilateral pairs. Part of each model’s error outside its training data reflects differences in where datasets place a keypoint rather than localization alone.

### E Adaptation methods

#### E.1 Adaptation baselines

##### DINOv3 feature matching

This training-free zero-shot baseline uses the off-the-shelf DINOv3 ViT-B/16 backbone without any pose training or target labels. For each held-out dataset, the reference feature of a keypoint is the mean last-layer patch feature at its visible labels in up to 300 training frames of every other dataset, averaged so that each source dataset has equal weight; features are sampled bilinearly at the label location from images resized to 384 × 384. On each test frame of the held-out dataset, the keypoint is placed at the location with the highest cosine similarity between its reference feature and the patch features, upsampled bilinearly to the input size and rescaled to the frame. Only keypoints that the target and at least one other dataset annotate are predicted, the same set the leave-one-out model was trained on.

##### DINOv3 + full tuning

The DINOv3 + full tuning baseline starts from off-the-shelf DINOv3 weights with a newly initialized head of the same architecture as Mighty Mouse’s (Section 2.1). It has no pooled-corpus pose training, but its visual backbone is pretrained, not randomly initialized. All backbone and head parameters are trainable. It is trained on the target dataset’s annotations alone.

##### Mighty Mouse + full tuning

All backbone and head parameters are trainable. Only annotated entries contribute to the supervised heatmap loss. Consequently, unannotated outputs can change as shared features adapt.

##### Mighty Mouse + LoRA

For each adapted attention and MLP projection matrix, we keep its pretrained weights frozen and learn a rank-*r* update, Δ*W* = (*α/r*)*BA*. The heatmap head is also fully trainable. We use *r* = 64 and *α* = 128; unannotated entries contribute no supervised loss. Adapters wrap the query, key, value and output projections of every attention block and both MLP projections of all twelve backbone blocks. *A* is initialized randomly and *B* at zero, so before the first update the adapted model computes exactly the base model.

##### Pseudo-label replay

We also evaluate the confidence-gated pseudo-label replay used by SuperAnimal. Predictions above a threshold of 0.6 become hard labels for unannotated channels, followed by full fine-tuning. This can improve on the teacher, but its protection is inconsistent: low-confidence predictions are discarded, while confident errors can be reinforced (Extended Data Fig. 10b,c). The base model’s confidence does carry information about its predictions (Extended Data Fig. 6): low confidence marks predictions that are wrong or keypoints that are hidden, high confidence marks accurate ones, and many keypoints that annotators marked occluded but the model predicts confidently are placed plausibly. High confidence does not, however, guarantee a correct prediction: hidden or out-of-view paws can be placed confidently at the image border. With thresholding, each prediction is either treated as a full label or discarded entirely.

#### E.2 Anchored LoRA

The trainable parameters are the same as for LoRA (Appendix E.1). A frozen copy of the base model provides teacher heatmaps on the same target frames. Ground truth, provided by the adapting lab, supervises annotated entries; confidence-weighted distillation supervises unannotated entries on channels learned by the teacher.

##### Anchoring objective

Let *f_θ_* be the adapted model (the student) and 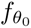 a frozen copy of the base model (the teacher), and let 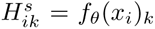 and 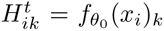 be their heatmaps for frame *x_i_* and keypoint channel *k*; both are spatial softmax maps that sum to one. A training entry (*i, k*) is *annotated* if the target lab labels keypoint *k* in frame *i*, as visible (Gaussian target *Y_ik_*) or as occluded (uniform target), and *unannotated* otherwise. With *A* the annotated entries, *K*_teacher_ the channels the base model was trained on, and

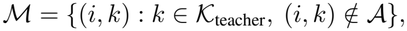

Anchored LoRA minimizes, on every minibatch,

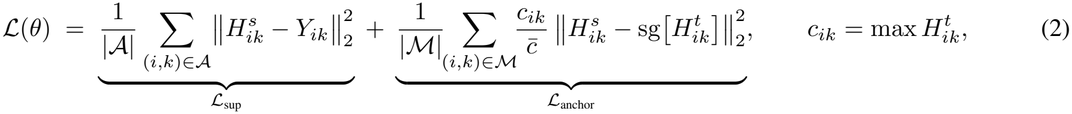

where the norms sum over heatmap pixels, sg[*·*] is a stop-gradient, and *c̅* is the mean of *c_ik_* over the anchored entries of the minibatch, so that the weights *c_ik_/c̅* average to one. The two terms are added with equal weight; there is no balancing hyperparameter. The teacher sees exactly the augmented images the student sees, so the anchor is enforced over the same distribution of crops, zooms and rotations used for training. *L*_sup_ is the loss of every other adaptation arm; anchoring adds only *L*_anchor_.

##### Why fine-tuning forgets

Every output channel reads from the same backbone features and, in the head, from the same 256-channel hidden layer before a per-channel 1 × 1 readout (Appendix B.1). A gradient step on *L*_sup_ therefore changes parameters shared by all channels. To first order, a parameter change Δ*θ* moves the heatmap of an unannotated entry by *J_ik_*Δ*θ*, where 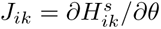 at *θ*_0_. Nothing in *L*_sup_ penalizes this change, so the unannotated channels drift with the shared representation, and with few annotated frames the drift can be large enough to lose a channel entirely. LoRA restricts Δ*θ* to a low-rank subspace of each adapted weight matrix. That limits how many directions the model can move in, but not which outputs those directions affect, and plain LoRA forgets on the masked-label protocol much as full tuning does (Section 3.3).

##### Confidence weighting rather than a threshold

The weight *c_ik_* is the peak of the teacher’s heatmap: high when the teacher localizes the keypoint sharply, low when the keypoint is out of view or the teacher is unsure. Uncertain entries thus pull less on the student, but they still pull, so their channels do not drift. A hard threshold, as in confidence-gated pseudo-label replay (Appendix E.1), removes every entry below it from the loss and leaves those channels without any constraint, and it requires choosing a threshold that the lab cannot tune without labels for exactly those keypoints.

Normalizing the weights to unit mean keeps *L*_anchor_ on the same scale as *L*_sup_, independent of how confident the teacher is on average, which is why the two terms can be added with equal weight.

##### What anchoring does not do

The anchor preserves the base model’s predictions; it does not improve them. On channels the lab does not annotate, the adapted model stays near the teacher, so its accuracy there is bounded by the base model’s accuracy on the lab’s images, and systematic errors of the base model, such as a constant offset on an unseen rig, are preserved rather than corrected. Channels the base model was never trained on (new keypoints) have no teacher and are learned from the lab’s labels alone, as in the other arms.

##### Cost

The teacher adds one forward pass of the frozen base model per training step, without gradients, plus the memory for a second copy of the weights. No corpus data, no labels beyond the lab’s own and no additional hyperparameters are needed. Algorithm 1 summarizes one training step.

##### Differences with pseudo-label replay

While pseudo-label replay uses a confidence threshold to determine if teacher outputs are used to train the student, Anchored LoRA instead uses confidence as a continuous weight, so uncertain predictions still constrain drift and the teacher is preserved more consistently across settings (see more below). Thus, pseudo-label replay may help when confidence is reliable, whereas Anchored LoRA is the safer choice when inherited keypoints must be retained.

###### Algorithm 1: One Anchored LoRA training step.

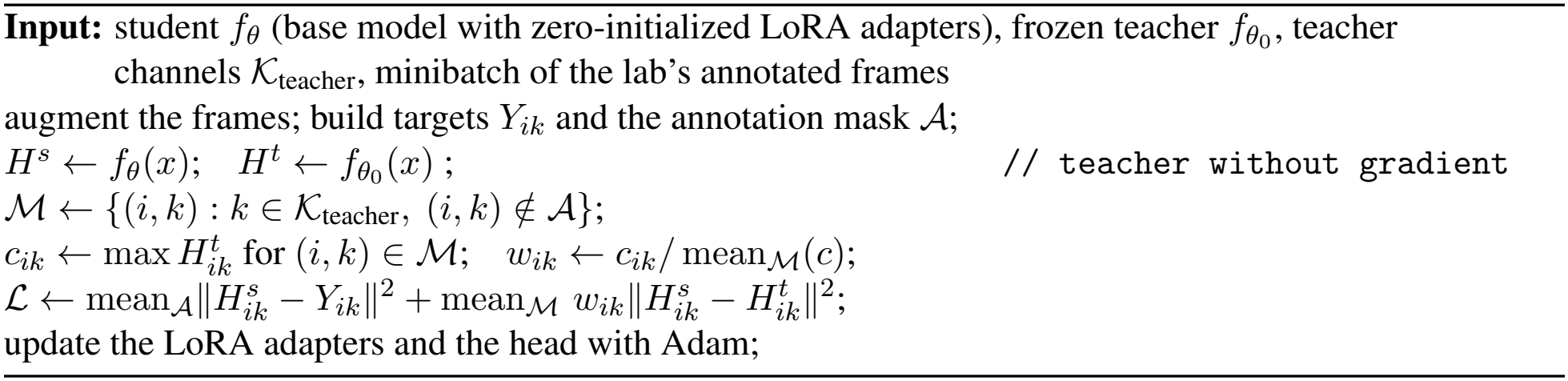

| **Input:** student *f*<sub>*θ*</sub> (base model with zero-initialized LoRA adapters), frozen teacher *f*<sub>*θ*<sub>0</sub></sub>, teacher channels 𝒦<sub>teacher</sub>, minibatch of the lab's annotated frames |
|---|
| augment the frames; build targets *Y*<sub>*ik*</sub> and the annotation mask 𝒜; |
| *H*<sup>*s*</sup> ← *f*<sub>*θ*</sub>(*x*); *H*<sup>*t*</sup> ← *f*<sub>*θ*<sub>0</sub></sub>(*x*) ; // teacher without gradient |
| ℳ ← {(*i*, *k*) : *k* ∈ 𝒦<sub>teacher</sub>, (*i*, *k*) ∉ 𝒜}; |
| *c*<sub>*ik*</sub> ← max *H*<sup>*t*</sup><sub>*ik*</sub> for (*i*, *k*) ∈ ℳ; *w*<sub>*ik*</sub> ← *c*<sub>*ik*</sub>/ mean<sub>ℳ</sub>(*c*); |
| ℒ ← mean<sub>𝒜</sub>‖*H*<sup>*s*</sup><sub>*ik*</sub> − *Y*<sub>*ik*</sub>‖<sup>2</sup> + mean<sub>ℳ</sub> *w*<sub>*ik*</sub>‖*H*<sup>*s*</sup><sub>*ik*</sub> − *H*<sup>*t*</sup><sub>*ik*</sub>‖<sup>2</sup>; |
| update the LoRA adapters and the head with Adam; |

### F Adaptation experiments

#### F.1 Setup

All methods use the target lab’s annotated frames. Models are initialized from the leave-one-out Mighty Mouse base model that excludes the target dataset, except for the DINOv3 + full tuning baseline. We use 2,000 steps and batch size 32, with the same optimizer and a single halving decay at step 1,000. *Full tuning* updates all parameters at a learning rate of 5 × 10^−5^. *LoRA* and *Anchored LoRA* insert rank-64 adapters (*α*=128, the standard scaling of the low-rank update by *α/r*) into the backbone’s attention and MLP projections at learning rate of 2 × 10^−4^, train the 42-channel head at 5 × 10^−4^, and freeze everything else. This results in 11.07M trainable parameters, 10.62M of them adapters, against an 85.7M-parameter backbone for ViT-B.

#### F.2 Masked-label evaluation

A transfer keypoint is one the shared model can estimate but the target lab never annotates. The lab has no labels for it, so its accuracy cannot be checked on the lab’s own data, and adaptation can corrupt it without any monitored metric changing. Existing pose benchmarks, including SuperAnimal’s, score only the keypoints the target annotates, so this failure does not appear in any of them.

##### Construction

For each target dataset, we select a keypoint or related group that is annotated both by the target and by at least one source dataset. We withhold its annotations from the adaptation training set and exclude those entries from the supervised loss, while keeping the remaining annotations unchanged. Adaptation then proceeds as it would for genuinely unannotated target keypoints. We evaluate the withheld outputs using the original labels on held-out test frames, which are never used for adaptation.

The adapted model has therefore been trained under exactly the conditions of a transfer keypoint while being evaluated with the rigor available for a supported one. Each selected masking setting requires separate adaptation runs but no additional annotation.

##### The masking settings

We selected 17 representative masking settings, on eight datasets, which span three axes. *(1) Keypoint character*: precise facial points (the pupil, on IBL, Cazettes and Cheese-3D), flip-entangled limb pairs on five rigs (wrists, on IBL, Cazettes, Kondo, Cheese-2D and Hantman-MV), points with an annotated neighbor (the nose tip on Facemap, beside an annotated nose top, and the nose tip and bottom on Kaufman and Hantman-MV), eye contours (Cheese-2D’s back corners, Hantman-MV’s four eye points), ears (Kaufman), a group of small distal points (Kaufman’s digit tips) and a midline point (Kondo’s lower lip). *(2) Teacher quality*: settings in which the base model is itself poor (Kondo’s lower lip and wrists) are included, so that the method’s bound is measured rather than assumed. *(3) Label isolation*: how far the withheld keypoint sits from anything the lab still annotates. All 17 settings were run using three independently sampled annotation subsets of *N* =10 frames, with a single model seed, and the same subsets for every method; comparisons are paired across the same subsets (Extended Data Fig. 10).

#### F.3 Few-shot adaptation per keypoint

Extended Data Fig. 12 splits Figure 3d by keypoint for four keypoints annotated by many datasets: nose tip, wrist, digit tips and ear base. Anchored LoRA has lower error than DINOv3 + full tuning at all three annotation budgets in 26 of the 31 dataset–keypoint panels.

#### F.4 Adaptation with all annotated frames

If a lab has already annotated a large number of frames (hundreds or thousands), the alternative to adapting Mighty Mouse is a dedicated model trained on those frames alone. We therefore train Anchored LoRA on every training frame of each dataset, starting from its leave-one-out base model (6,000 steps, otherwise the settings of Appendix F.1), and compare it with a dedicated model trained from DINOv3 on the same frames with the base-model recipe (14,000 steps; Appendix B.3) (Extended Data Fig. 13). Anchored LoRA’s median error is comparable to or lower than the dedicated model’s on all 14 datasets (lower on seven; at most 8%, or 0.23 pixels, higher on the rest), and with only 50 annotated frames it is within 11% of the dedicated model on the eight datasets with fewer than 1,000 training frames. The mean error of Anchored LoRA is lower on ten of the 14 datasets, by up to 33% (Kondo, Cazettes), because the base model prevents many of the large errors a model trained on one lab’s frames makes. Unlike the dedicated model, the adapted model also predicts every keypoint of the vocabulary; how well it retains the keypoints the lab does not annotate is measured with the masked-label protocol (Appendix F.2).

**Extended Data Fig. 10:**
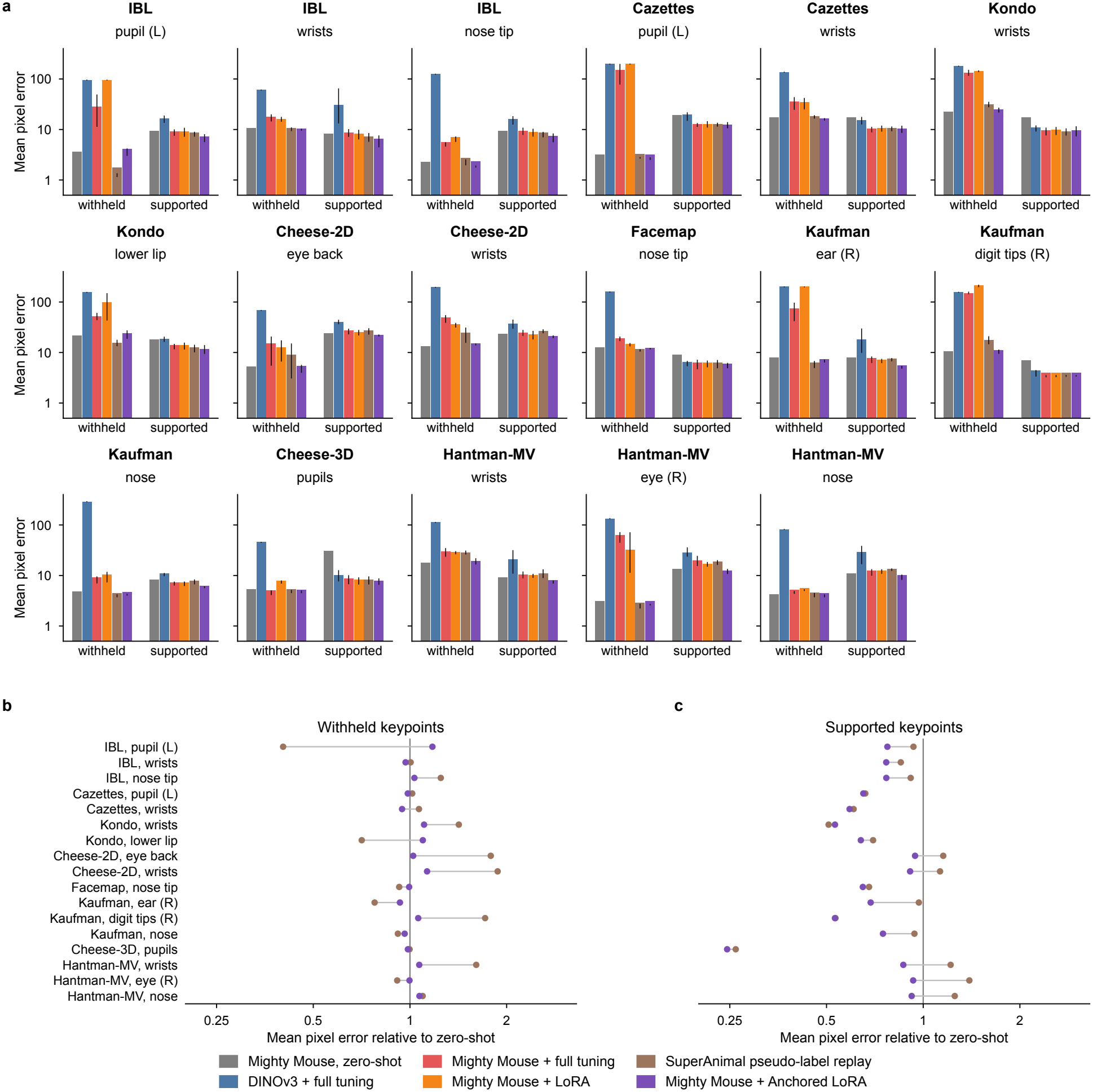
Anchored LoRA preserves zero-shot accuracy on withheld keypoints. **a,** Mean pixel error on held-out test frames for six methods: zero-shot Mighty Mouse, DINOv3 with full fine-tuning, Mighty Mouse with full fine-tuning, Mighty Mouse with LoRA, Mighty Mouse with Anchored LoRA, and SuperAnimal pseudo-label replay. Each panel names the target dataset and the keypoints whose labels were withheld during adaptation. Supported keypoints were learned from other datasets and remained labeled during adaptation. The zero-shot baseline is the frozen leave-one-out Mighty Mouse model. All adaptation methods used the same three sets of *N* = 10 annotated frames. Bars show the mean across sets on a log scale. Whiskers show the range. **b,** Mean pixel error on withheld keypoints for SuperAnimal pseudo-label replay (brown) and Anchored LoRA (purple), relative to the zero-shot Mighty Mouse model. Each row shows one setting. The vertical line at 1 marks the zero-shot baseline. **c,** Mean pixel error on supported keypoints relative to the same baseline. Colors and rows are as in **b**.

**Extended Data Fig. 11:**
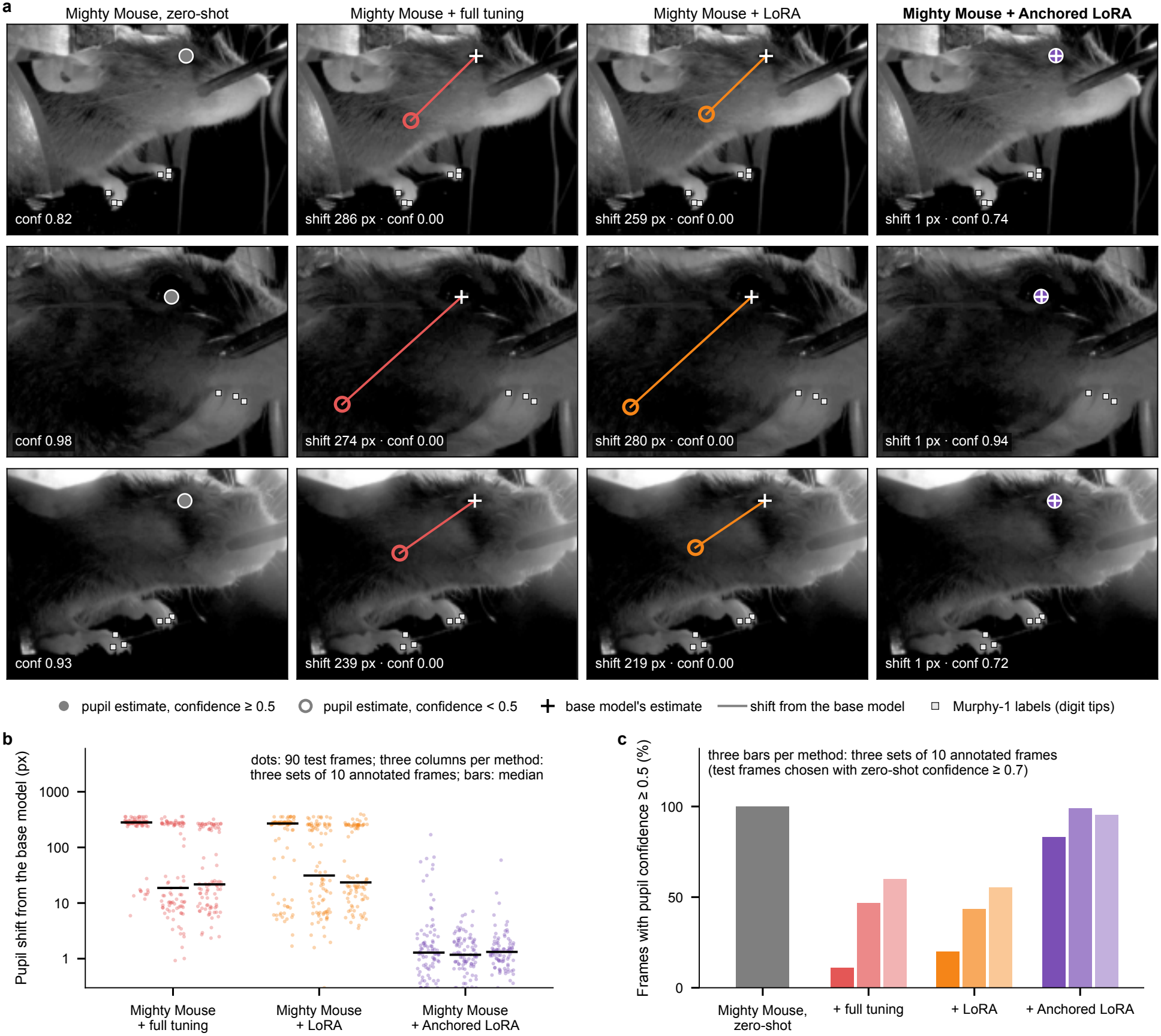
A transfer keypoint under adaptation. Murphy-1 has no pupil labels, so the base model learned the right pupil from other datasets. Rows show test frames with base-model pupil confidence *≥* 0.7. Columns show predictions before and after adaptation on 10 frames. Filled markers indicate confidence *≥* 0.5 and hollow markers indicate lower confidence. White crosses mark base-model predictions and red squares mark Murphy-1 annotations. Across 90 frames, median displacement from the base prediction was 1.2–1.3 pixels for Anchored LoRA, 19–281 for full fine-tuning and 23–269 for LoRA (ranges across three annotation subsets). **b**, Shift of the pupil estimate from the base model’s estimate on all 90 such test frames, for three independent sets of 10 annotated frames (dots, frames; bars, medians; logarithmic scale). **c**, Percentage of these frames on which the pupil keeps a confidence of at least 0.5; zero-shot is 100% because the frames were selected for a base-model confidence of at least 0.7.

**Extended Data Fig. 12:**
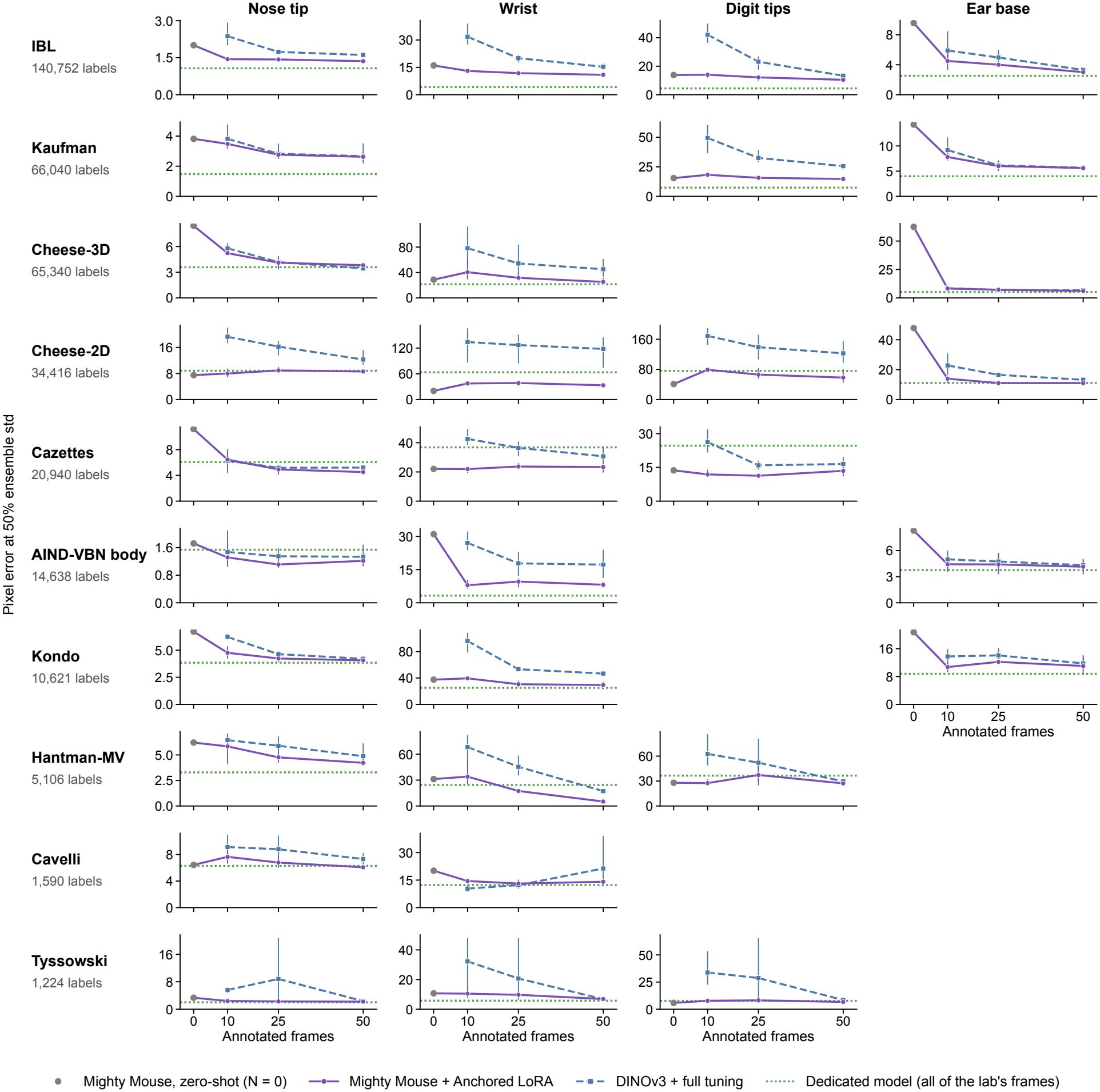
Few-shot adaptation per keypoint. Figure 3d scored separately for each keypoint. Columns are the four keypoints annotated by the most datasets (left and right pooled; digit tips pool digits 1–4); rows are the datasets that annotate at least two of them, ordered by label count (below each name). Each panel shows pixel error at the 50th-percentile ensemble-std operating point (Appendix B.4) against the number of annotated frames, for the Mighty Mouse leave-one-out model zero-shot (*N* =0, gray), Anchored LoRA (purple) and DINOv3 + full tuning (blue, dashed); the dotted green line is the dedicated model trained on all of the lab’s frames. Points are the mean over three random draws of annotated frames; bars span the draws. Empty panels: the dataset does not annotate that keypoint.

**Extended Data Fig. 13:**
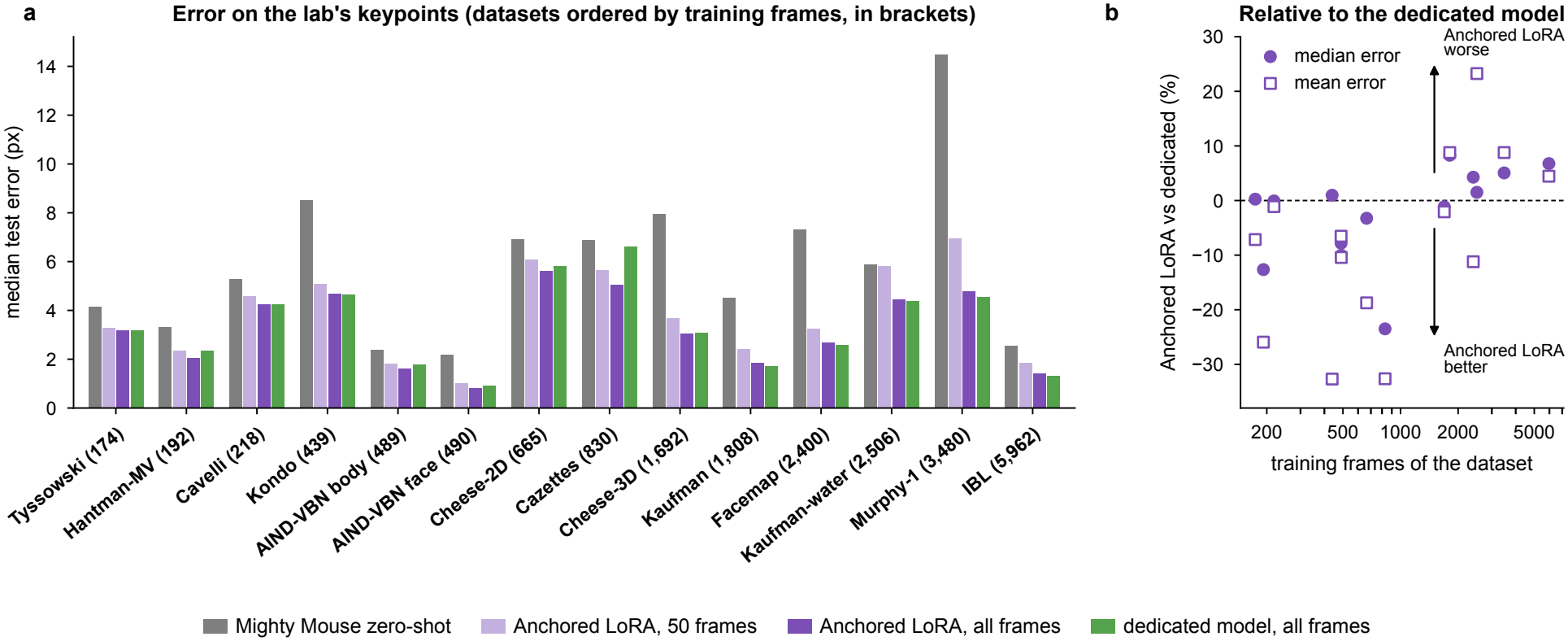
Adaptation with all annotated frames. **a,** Median pixel error on each dataset’s annotated test keypoints for the Mighty Mouse leave-one-out model zero-shot (gray), Anchored LoRA on 50 annotated frames (light purple; mean over three random draws), Anchored LoRA on all training frames (purple) and the dedicated model trained from DINOv3 on the same frames (green). Datasets are ordered by number of training frames (in brackets). **b,** Error of Anchored LoRA on all frames relative to the dedicated model, for median (filled) and mean (open) error, against the number of training frames; below zero, Anchored LoRA is more accurate.

### G International Brain Lab analyses

Mighty Mouse keypoints were obtained for the IBL by taking the leave-one-out backbone and performing fine-tuning via Anchored LoRA on all 5,962 train frames, using three seeds with different train/val splits. Inference was then run for each model on two synchronized videos (one camera on each side of the mouse). Keypoints were concatenated across views for the neural encoding analysis; all other analyses referenced in this section use left camera only.

#### G.1 Lick removal

Figure 4b shows the face traces with licking-locked movement removed: lick times were taken from Mighty Mouse’s own tongue detections (computed following the IBL pipeline, IBL et al., 2022), movement locked to each lick and to the lick rate was regressed out, and the 4–11 Hz lick-rhythm band was removed during licking. Extended Data Fig. 14 shows the same trials without this lick-removal step.

#### G.2 Neural correlations across IBL sessions

We repeated the analysis of Fig. 5a,b on each of the ten IBL sessions, asking how strongly each Mighty Mouse body-part group relates to neural population activity beyond what IBL’s existing signals capture. All signals were resampled to the 60-Hz time bins of the neural data. Neural activity was each neuron’s spike count, smoothed with a Gaussian of two bins, high-pass filtered at 0.1 Hz, z-scored and reduced to its first 50 principal components.

##### Shared movement

When the mouse moves, most body parts and many neurons change together, so raw correlations largely reflect whether the animal is moving at all. We summarized this with a single shared-movement signal: the first principal component of all z-scored movement signals of the session (the speeds of the Mighty Mouse keypoints, the speeds of IBL’s paw and nose tracking, whisker motion energy and wheel speed). It is not locked to trial events. We removed it from every behavioral signal by linear regression and then high-pass filtered each signal at 0.1 Hz.

##### Residual body-part traces

Each body-part group (eye outline, ear, whisker pad with the nose top and bottom, mouth, and the digit tips relative to the wrist) is represented by the *x* and *y* traces of its keypoints. We predicted these traces with ridge regression from IBL’s eight signals (paw speed and position, nose-tip speed and position, tongue visibility, whisker motion energy and pupil diameter) and the shared-movement signal, each at lags from −0.5 to +0.5 s in 0.1-s steps. The session was split into two halves of alternating one-minute blocks; the regression was fit on one half and applied to the other, in both directions, and we kept the residual: the part of each trace that IBL’s signals and shared movement do not predict.

##### Canonical correlation

For each group, we fit a ridge-regularized canonical correlation analysis between the residual traces and the 50 neural components on one half and measured the correlation of each canonical pair on the other half, averaging over the two directions. A pair was counted as reliable when this held-out correlation exceeded the 95th percentile of a null distribution obtained by circularly shifting the behavior by at least two minutes (20 shifts). Across sessions, the median held-out correlation of the first canonical pair was 0.38 for the whisker pad, 0.32 for the mouth, 0.21 for the eye outline, 0.21 for the digits and 0.20 for the ear.

#### G.3 Autoencoder training

We trained autoencoder models with a ResNet-18 encoder and a residual decoder (He et al., 2016), using a 50-dimensional latent space. A single model was shared across all sessions and both camera views. The dataset consisted of 118,004 images from the left- and right-camera videos pooled across 79 IBL sessions, randomly partitioned at the image level into 112,104 training samples and 5,900 validation samples.

**Extended Data Fig. 14:**
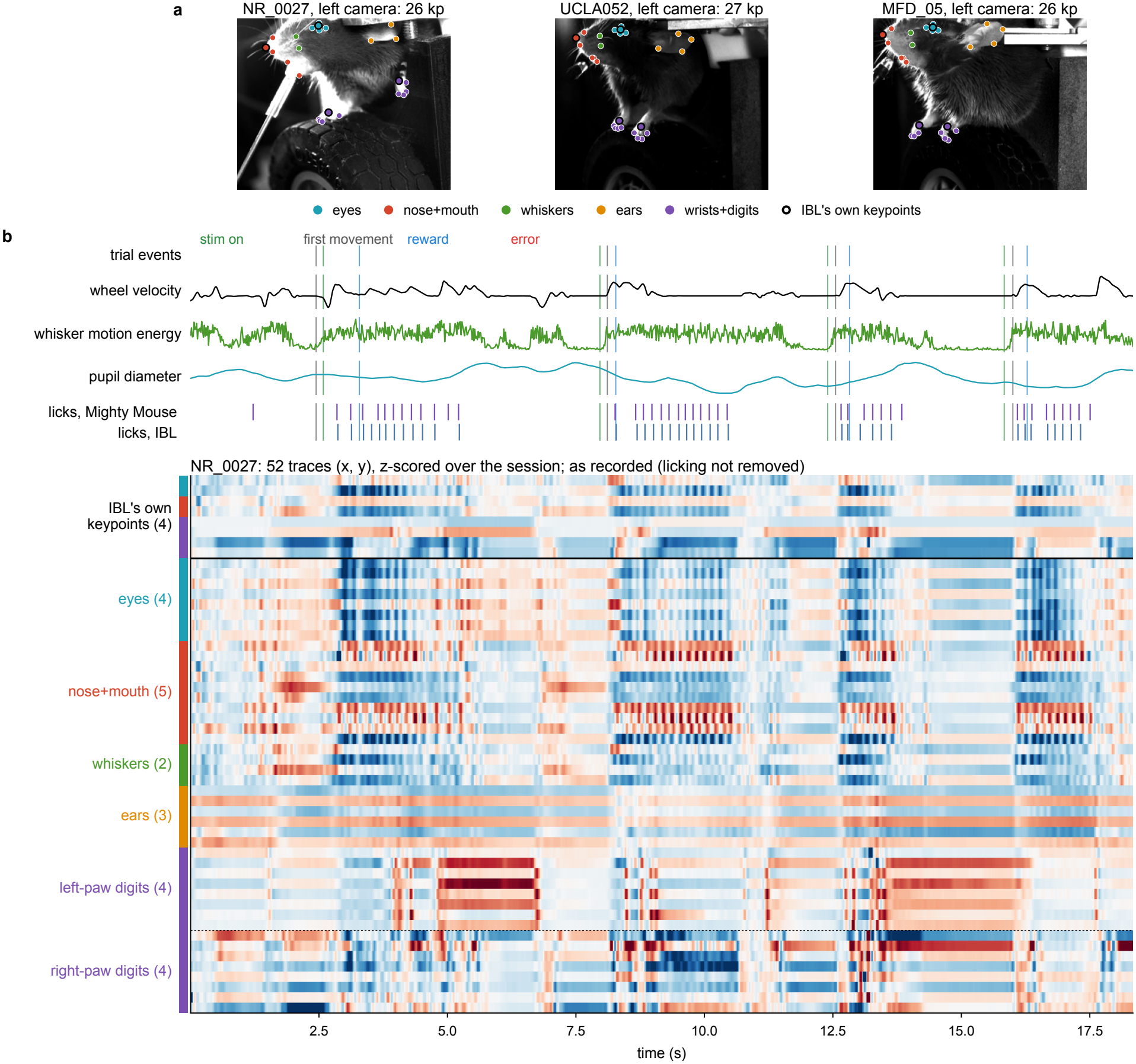
IBL movement traces before removal of lick-related movement. **a,** Example frames from the three IBL sessions shown in Fig. 4a. **b,** The same four trials as in Fig. 4b, with lick-related movement retained in the facial traces.

Training and validation frames were selected using a PCA–*k*-means sampling procedure (Wang et al., 2026a). High-motion frames from each left-camera video were projected onto 32 principal components and clustered into 250 groups using *k*-means, with the frame nearest each cluster center selected as a representative anchor. The anchor frames were sorted chronologically, and the selection was expanded to include the immediately preceding and following frames (*±*1 frame). After removing duplicate frame indices, the same set of indices was used to extract frames from both camera views, yielding a total of 118,004 images.

The autoencoder was implemented using the BEAST package (https://github.com/paninski-lab/beast) and trained from scratch by minimizing the mean squared reconstruction error. We used the AdamW optimizer with a weight decay of 0.05 and configured momentum coefficients of (*β*_1_, *β*_2_) = (0.9, 0.95). We adopted a cosine one-cycle learning rate schedule (Smith et al., 2019), implemented using PyTorch’s OneCycleLR scheduler within BEAST and updated once per epoch. The learning rate increased from 10^−5^ to a maximum of 10^−4^ during the first 15% of training and subsequently decayed to approximately 10^−7^. The scheduler’s default momentum cycling was retained. The models were trained for 800 epochs with a batch size of 256 and bfloat16 mixed precision. Validation loss was evaluated every five epochs, and the checkpoint with the lowest validation reconstruction loss was selected for subsequent latent feature extraction. Input images were resized to 224 × 224 pixels, represented as three-channel images, and normalized using the ImageNet channel-wise means and standard deviations. During training, random horizontal flipping and random cropping or padding were applied with probabilities of 0.5 and 0.4, respectively. No random augmentation was applied during validation. Detailed training hyperparameters are provided in Table 5.

**Table 5:** Autoencoder model and training hyperparameters.

| Hyperparameter | Value |
|---|---|
| Backbone | ResNet-18 |
| Input | 224 × 224 RGB frames from the left and right cameras |
| Latent dimension | 50 per camera (100 concatenated) |
| Training data | Left- and right-camera frames from 79 IBL sessions |
| Objective | Mean-squared reconstruction error |
| Optimizer / schedule | Adam, learning rate 5 × 10<sup>−5</sup>; cosine schedule with 15% warm-up |
| Batch size / epochs | 64 / 800 |

#### G.4 Neural encoding

The neural encoding experiment is conducted on the IBL dataset, in which head-fixed mice move a Gabor patch on a screen with a wheel after stimulus onset (IBL et al., 2021; IBL et al., 2025). We define each trial as a 1-s window aligned to stimulus onset. To train the neural encoding models, we randomly sample stimulus-onset-aligned trials and retain only neurons whose mean firing rate in the training set exceeds 1 Hz, thereby excluding inactive neurons. We split trials into training, validation, and test sets. Models are trained on the training set, selected using the validation set, and evaluated on the held-out test set (Fig. 5c,d). To capture the relationship between behavior and neural activity within each session, we train a separate neural encoding model for each of the ten sessions.

Neural encoding models receive the same task and behavioral variables—block, choice, reward, wheel position, and left- and right-whisker signals—together with IBL keypoints, Mighty Mouse keypoints, or autoencoder latents. The keypoint features are each keypoint’s position and absolute speed. Each input column is *z*-scored within a session using statistics computed from the training set. Neural responses are represented as spike counts in *T* =60 time bins (*≈* 16.7 ms). Spike counts are Gaussian-smoothed (*σ*=2 bins) and *z*-scored per neuron using training-set statistics.

We quantify held-out prediction accuracy as bits per spike (BPS). BPS measures how much better a model predicts the observed spike counts than a null model that predicts each neuron’s mean firing rate, normalized by the number of observed spikes (Pei et al., 2021; Andre et al., 2026). Before computing BPS, we transform predictions from *z*-scored units back to firing-rate units. For neuron *n*, we compute

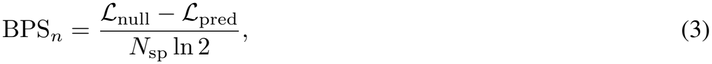

where *L*_null_ and *L*_pred_ are the negative log-likelihoods of the null and predictive models, respectively, and *N*_sp_ is the number of observed spikes. BPS is expressed in base-2 units; a value of zero indicates performance equal to the mean-rate baseline, and larger values indicate more accurate predictions. The mean BPS over the middle 75% of each session’s neurons was reported. Neurons were ranked by the average of the two compared models’ BPS, and those below the 12.5th or above the 87.5th percentile of the session were excluded, so that the selection favors neither model.

To test whether the result is consistent across model classes, we use a linear reduced-rank regression (RRR) model (Stringer et al., 2019) and a nonlinear temporal convolutional network (TCN) adapted from Facemap (Syeda et al., 2024). RRR tests whether the behavioral representation improves a low-dimensional linear mapping to neural activity, whereas the TCN can additionally represent nonlinear and temporally extended relationships.

For input features *x_t_∈* ℝ*^F^* at time bin *t*, the RRR model predicts the response of neuron *n* as

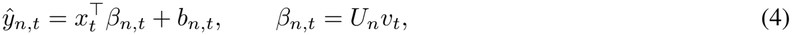

where *U_n_ ∈ ℝ^F^*^×*K*^ contains neuron-specific feature weights and *v_t_ ∈* ℝ*^K^* is a temporal basis shared across neurons. This factorization constrains the time-varying regression weights to *K* shared components. We use *K*=3 components and minimize mean-squared error with an *ℓ*_2_ penalty (*λ*=200). We select *K*, *λ*, and the learning rate using validation data from one session (5ae68c54) and then fix them for all sessions.

The TCN learns nonlinear temporal filters spanning the trial window before predicting each neuron’s activity. Table 6 summarizes its architecture and training hyperparameters.

**Table 6:** TCN model and training hyperparameters.

| Hyperparameter | Value |
|---|---|
| Input dimension | Behavioral + keypoint features: 48 (IBL), 144 (MM), 110 (Au-toencoder) |
| Temporal filters | 10 |
| Temporal kernel size | 60 |
| Core layers | 1 |
| Latent dimension | 256 |
| Readout layers | 1 |
| Output dimension | Neuron count |
| Temporal filter initialization | Gabor wavelets |
| Wavelet / latent nonlinearity | ReLU / ReLU |
| Temporal smoothness penalty | 0.5 on the first differences of the filter bank |
| Loss | MSE on Gaussian-smoothed (*σ* = 2), per-neuron z-scored spikes |
| Optimizer / schedule | AdamW (wd 0.05), peak lr 10<sup>−4</sup>, OneCycle (15% warm-up) |
| Batch size / steps | 64 / 30,000 |

### H Image reconstruction from keypoints

To further investigate how informative Mighty Mouse (MM) keypoints are about animal pose in the International Brain Lab (IBL) dataset, we tested how much of the mouse’s appearance could be recovered from the keypoints alone (Wu et al., 2020; Whiteway et al., 2021). We trained two keypoint-to-image decoders on the same video frames as the autoencoder for 78 sessions, with one session excluded because the left camera contained only six of the 11 existing IBL keypoints due to pose estimation errors. One model used the coordinates of 42 MM keypoints and the other used the 11 existing IBL keypoints with the same architecture. For each session, we used 750 frames (250 anchor frames and their immediate neighbors, with duplicates removed) and held out approximately 5% of contiguous windows of sampled frames for validation. We mapped each native IBL coordinate *u* to the 320×256 frame using *u^′^* = (*u* + 0.5)*/s −* 0.5 (*s*=4 for the left camera and *s*=2 for the right). We standardized each coordinate using its training-set mean and standard deviation. We resized unaligned grayscale targets to 224×224 by area interpolation, scaled them to [0, 1] and replicated them across three channels before ImageNet normalization.

In both models, a multilayer perceptron (MLP) with two 256-unit hidden layers and GELU activations mapped the coordinates to a 50-dimensional latent, which a ResNet decoder used to reconstruct the corresponding frame (Extended Data Fig. 15a). A linear layer projected the latent to a 512 × 7 × 7 feature map. Each of four residual stages contained two blocks with batch normalization and ReLU. We used transposed convolutions for upsampling. The first block applied two 3 × 3 convolutions while preserving the feature map’s dimensions. The second block in each stage doubled the feature map’s height and width. The four stages produced 256, 128, 64, and 64 channels. The final upsampling layer used a 7 × 7 kernel and a stride of 2 for 224×224 reconstruction.

We trained both models for 500 epochs on 110,858 frames, using random initialization with a fixed seed, Adam optimizer (*β*_2_ = 0.999, *ɛ* = 10^−8^), a batch size of 64, and pixel-wise mean squared error. A cosine one-cycle schedule updated the learning rate once per epoch, increasing it from 1.25 × 10^−6^ to 1.25 × 10^−5^ at epoch 75 and reducing it to 1.25 × 10^−6^ at epoch 500. The schedule cycled *β*_1_ from 0.95 to 0.85 and back to 0.95. We used the final checkpoint of each model for all comparisons.

Across 5,654 held-out frames, the MM model achieved 9.7% lower mean squared reconstruction error than the IBL model (0.0966 vs. 0.1069 on normalized pixel intensities). We used Session 57 as an example for further evaluations. In a held-out right-camera frame, while both models recovered the approximate image, the Mighty Mouse reconstruction more closely reproduced the bright lower edge of the ears and the paws (Extended Data Fig. 15b). For visualization, we subtracted the same session-mean image from the raw frame and both reconstructions and applied a threefold contrast gain. Across all 749 sampled right-camera frames in Session 57, MM reconstructions explained 81.9% of the variance across frames, compared with 74.5% for IBL reconstructions (Extended Data Fig. 15c). We computed the explained fraction as 1 −∑*_p_* Var*_t_*(*I_p_ − Î_p_*)/∑*_p_* Var*_t_*(*I_p_*), where *I_p_* and *Î_p_* are the observed and reconstructed intensities at pixel *p* across frames *t*. These results suggest that MM keypoints retain more information about the mouse’s appearance than the existing IBL keypoints.

**Extended Data Fig. 15:**
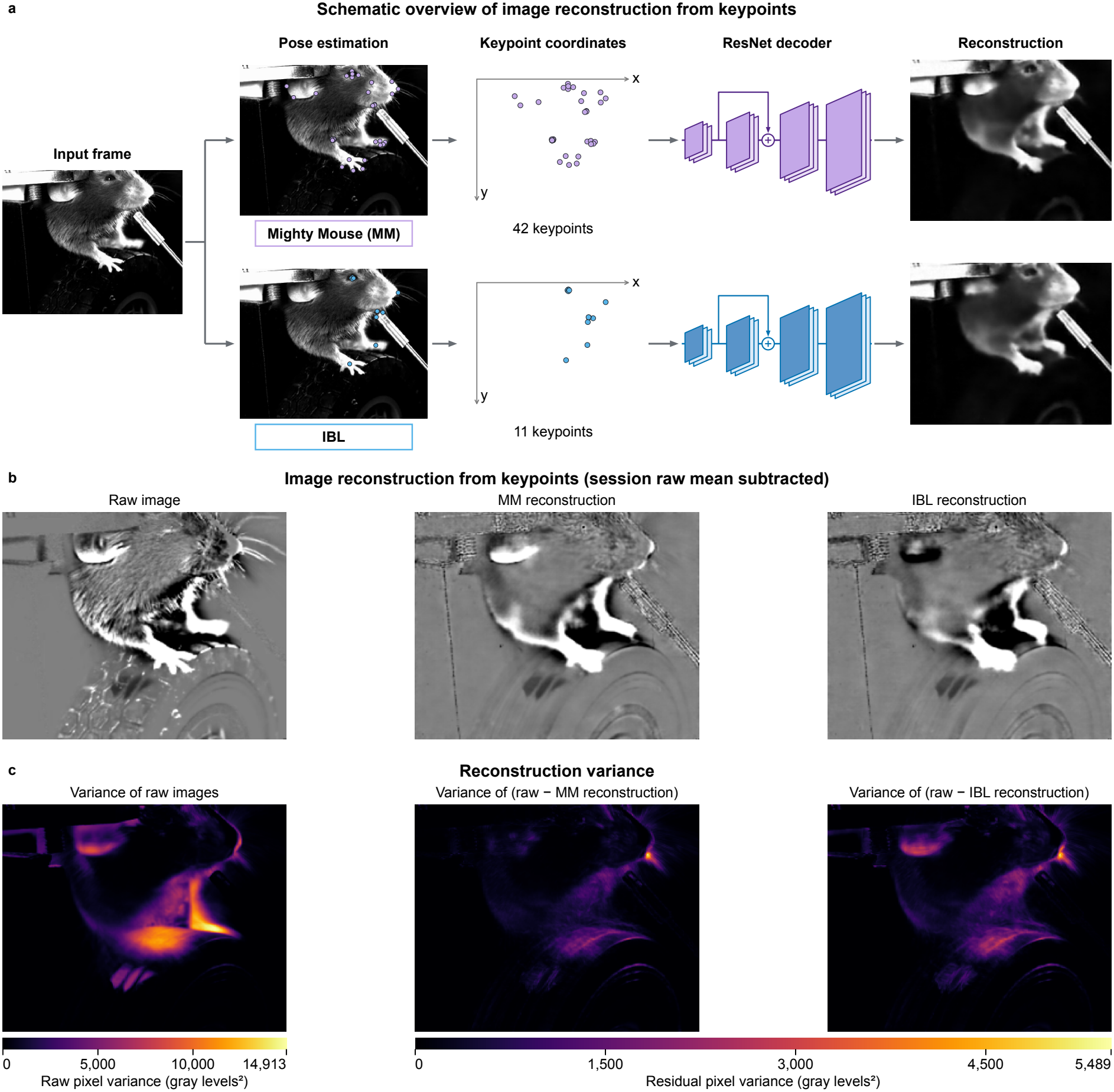
Mighty Mouse enables more faithful keypoint-to-image reconstruction. **a,** Schematic of the reconstruction pipeline. Each input frame is processed by Mighty Mouse (MM; top, purple) and Lightning Pose (IBL; bottom, blue) to estimate keypoint coordinates (42 keypoints for MM, 11 for IBL). The resulting coordinates are then passed to two separate ResNet decoders with identical architectures to reconstruct the images. **b,** Example raw frame (left) and reconstructions from MM (middle) and IBL (right) keypoints. The mean raw image of the session was subtracted from all three images to highlight deviations. MM reconstruction better reproduces the lower edge of the ear and the paw than the IBL reconstruction. **c,** Pixel-level variance across 749 sampled frames from the right camera in Session 57. The maps show the variance of the raw frames (left) and of the reconstruction residuals (the reconstruction subtracted from the raw frame) for MM (middle) and IBL (right). All variances are in gray levels. The two residual maps share another color scale for clearer visualization. Reconstructions from MM keypoints explained 81.9% of the variance across frames, compared with 74.5% for IBL.

### I Related work

#### Pose estimation

Markerless animal pose estimation typically uses experiment-specific keypoints: researchers label frames, train a model, and apply it to videos from the same setup. DeepLabCut (Mathis et al., 2018), SLEAP (Pereira et al., 2022), and Lightning Pose (Biderman et al., 2024a) established this workflow, with later extensions for multiple camera views (Nath et al., 2019; Dunn et al., 2021; Aharon et al., 2026b). Larger animal pose benchmarks (Yu et al., 2021) and evidence that pretraining improves out-of-domain robustness (Mathis et al., 2021) motivated models that transfer across experiments. SuperAnimal (Ye et al., 2024) combines datasets into a shared vocabulary and fine-tunes the resulting model for new targets, but its released models focus on freely moving animals. Facemap (Syeda et al., 2024) provides a pretrained model for head-fixed mice but is limited to a fixed facial vocabulary; on the facial keypoints both models predict, Mighty Mouse is at least as accurate on Facemap’s own test set and more accurate on most keypoints from the side-view cameras of labs neither model was trained on (Extended Data Fig. 8). PrimateFace (Parodi et al., 2025) extends facial detection and keypoint estimation across human and non-human primates. BEAST (Wang et al., 2026a) learns experiment-specific representations from unlabeled video using masked autoencoding and temporal contrastive learning; BEAST3D (Wang et al., 2026b) learns 3D representations from calibrated multi-view videos through Gaussian-splat reconstruction. These approaches broaden behavioral representation learning. Our focus is complementary: pooling heterogeneous annotations for head-fixed mouse pose and preserving inherited outputs when a target lab supervises only part of the vocabulary.

#### Retaining capability under adaptation

Forgetting under sequential training dates to McCloskey et al., 1989 (reviewed by French, 1999), and continual learning (De Lange et al., 2022) offers three remedies: constraining the parameters an earlier task relied on (Kirkpatrick et al., 2017; Zenke et al., 2017), replaying stored examples from it (Rebuffi et al., 2017; Rolnick et al., 2019), and regularizing the adapted model toward its own pre-adaptation predictions (Li et al., 2018; Shmelkov et al., 2017; Douillard et al., 2021), the last resting on distillation (Hinton et al., 2015). Our objective belongs to this third family, but what is at risk differs: not an earlier task with data of its own, but a subset of output channels, evaluated on the new task’s images. SuperAnimal’s replay is a hard-label version of the idea: it runs the pretrained model on the fine-tuning frames, keeps predictions whose confidence clears a threshold, and uses them as labels during full fine-tuning, as in continual semantic segmentation (Douillard et al., 2021). We distill the full heatmaps instead, each weighted by the model’s confidence, so an uncertain prediction is used weakly rather than dropped, and the student inherits the teacher’s uncertainty instead of a label’s false certainty.

The parameter-efficient form we build on is LoRA (Hu et al., 2021), following adapter transfer (Houlsby et al., 2019): the pretrained weights stay frozen, and each weight matrix gains a low-rank update, cutting the trainable parameters to a fraction of the model (about 13% here, Appendix F.1). Low-rank updates are therefore widely presumed conservative (Biderman et al., 2024b), in contrast to full fine-tuning, which can distort pretrained features (Kumar et al., 2022); Section 3.3 shows this presumption fails for the channels a lab does not annotate (as also found for merged LoRA adapters in language models; Aharon et al., 2026a), so we use it for efficiency and pair it with the anchor for protection.

### J Supplementary videos

All supplementary videos are available at https://shorturl.at/SX219. Markers are as in Figure 1a, and predicted keypoints are shown at confidence of at least 0.7 unless stated otherwise.

**Supplementary Video 1.** The annotated corpus: for every camera view of every dataset, 50 annotated frames chosen to be as different from each other as possible, with all of their ground-truth labels (Figure 1; Cheese-3D represents the rig it shares with Cheese-2D).

**Supplementary Video 2.** Mighty Mouse predictions of all 42 keypoints on up to 50 held-out test frames per camera view, from the model trained on all fourteen datasets.

**Supplementary Video 3.** Zero-shot tracking of consecutive frames from both Kaufman cameras at one third speed by the leave-one-out model, which never saw any frame from this lab.

**Supplementary Video 4.** Zero-shot transfer keypoints, as in Extended Data Fig. 5: on held-out test frames of each dataset, its leave-one-out model, which never saw that dataset, shows only the keypoints the dataset does not annotate.

**Supplementary Video 5.** The masked-label protocol of Figure 3e,f on three settings (Kaufman right digit tips, Cazettes pupil, IBL pupil): the same held-out test frames under the zero-shot model, full fine-tuning, LoRA and anchored LoRA (*N* =10), with each model’s estimate of the withheld keypoint at any confidence and its held-back annotation circled; LoRA loses the withheld keypoint in all three settings and full fine-tuning in two, while anchored LoRA keeps it at zero-shot accuracy.

**Supplementary Video 6.** Anchored LoRA tracking consecutive frames of the IBL left camera at half speed, in a session not used for training (the Figure 4 example, trials 100–103), with stimulus onset, first movement and feedback marked on a timeline below.

**Supplementary Video 7.** The clip of Supplementary Video 6 next to Mighty Mouse traces of licking (tongue tip and lower lip), the left paw (wrist and digit tips) and the wheel position, aligned to the trial events, showing licking bouts and wheel turns locked to each trial.

